# Community-Driven Programming to Strengthen Scientific Conference Experiences: A First Look at Black In Neuro and Black In Micro Event Outcomes

**DOI:** 10.64898/2026.12.24.776703

**Authors:** Victoria P. McCray, Angeline J. Dukes, Nikea Pittman

**Author notes:** contributed equally (Angeline J. Dukes, Nikea Pittman).

## Abstract

This study establishes a program evaluation design for Black scientist-led community-driven programming. Black In Neuro and Black In Micro collaborated to develop an assessment to benefit future BlackInX programming and measure their outcomes. Black scientist-led events, including BlackInX conferences, broadly aim to address persistent marginalization in STEM conferences and foster professional development. Here, we assessed five BlackInX events (Black In Neuro Week 2023, Black In Micro Week 2023, and sessions at Society for Neuroscience, American Society for Microbiology, or American Society for Virology) using post-event surveys (N=191) to examine attendee-perceived benefits in belonging, inclusion, accessibility, and career value. Mixed-methods analysis combined Likert-scale ratings with inductive thematic coding. Both hybrid/online and in-person events achieved high belonging ratings (>4/5), with no significant differences for sense of belonging, resource awareness, or community connections. In-person events received higher ratings for inclusiveness (M=4.62 vs 4.08) and team responsiveness (M=4.44 vs 3.98), and hybrid/online events for recommendation likelihood (M=4.91 vs 4.70); after false discovery rate (FDR) correction across 11 indicators, only the inclusiveness difference remained (q = .048). Variation within Black groups proved as meaningful as variation across racial groups. Black/African participants gave lower average ratings than most other groups; after FDR correction, only event length differed across groups, and this difference did not remain after adjusting for event attended. Qualitative analysis revealed knowledge gained, community connection, and identity representation as primary themes. This study provides pilot methodology for systematic program evaluation. Overall, Black scientist-led community-driven programming positively impacts attendee conference experiences across racial groups with meaningful variation in the Black diaspora.

## Introduction

### Professional Development at Scientific Conferences

Scientific research conferences are invaluable spaces for the professional growth of scientists. Conferences are venues to network on an international scale, establish collaborations, share one’s own research findings, gain insight into the novel directions the field is headed, as well as bolster one’s professional development (PD) (Atkas & Demirel, 2019; Wenger, 2025). However, not everyone feels equally welcomed into all scientific spaces (Sarabipour et al., 2021). Whether it is due to the conference having significant gender disparities, a lack of disabled scientist representation and accommodations, or minimal representation of scientists from certain racial or ethnic groups , a lack of inclusivity can diminish one’s sense of belonging in the space (Carroll, 2022). Particularly for trainees and early career researchers, this can reduce their access to opportunities as conferences serve as informal learning spaces (Hauss 2020).

Most major scientific conferences such as the Society for Neuroscience (SfN) Annual Meeting and the American Society for Virology (ASV) Annual Meeting host PD sessions in addition to scientific talks. These PD sessions and social events serve as important formal and informal mentoring spaces where essential professional wisdom is imparted onto the next generation of scientists (James, 2020). Examples of these sessions include *Navigating Your Career Roadmap in a Changing Landscape*, *Leadership at Every Step of the Journey,* and *Telling Your Story to the Public: Tools to Make Your Science Visible* (SfN 2025, ASM Microbe 2025). During these events, longer-lasting connections and mentoring relationships can arise as attendees exchange experiences, social media and other networking information. Recently, these PD sessions increasingly discuss diverse perspectives of pursuing a scientific career, including as an LGBTQ+ person, a person of color, as a disabled person, a parent, or other intersectional identities (Maringer, 2025; Segarra 2017; Segarra, Batch et al 2020).

Reaching across multiple disciplines in STEM, conferences organized by the Annual Biomedical Research Conference for Minoritized Scientists (ABRCMS) and the Society for the Advancement of Chicano/Hispanic and Native American Students (SACNAS) have integrated identity-based experiences as a central component of their PD sessions. For over two decades, they have supported trainee career development, through workshops such as *Mentoring Matters! Inclusive Strategies to Increase Diversity in the STEM Workforce, Lessons from Disabled Scientists,* and *Un Paso Pa’lante: Putting Hispanic/Latinx STEM Doctoral Students on the Path to Teaching at Community Colleges* (ABRCMS 2024, SACNAS 2022). These PD sessions are prime examples of community-driven programming.

Community-driven programming is a bottom-up approach that empowers members of a community to identify their own needs and develop interventions that can best meet those needs (Wallerstein & Duran 2006). It entails leveraging community knowledge and adjusting event topics to suit the current climate. In STEM higher education, it is often senior scientists from marginalized groups who develop PD workshops to enhance the professional growth of trainees from those same communities (Jimenez, 2019). Historically marginalized scientists have been leading the charge to have more intentionally inclusive community-driven programming at field-specific conferences like SfN and ASV.

### Black Scientist-Led Events for the Broader STEM Community

There are many different groups of historically marginalized scientists that develop community-driven programming in order to better support others with similar identities (Maringer, 2025; Segarra 2017; Segarra, Batch et al 2020). This publication specifically focuses on the efforts of the Black scientific community. Historically, Black scholars have organized collective action to provide PD opportunities and broaden participation in science fields. As examples, the National Organization for the Professional Advancement of Black Chemists and Chemical Engineers (NOBCChE), National Society of Black Engineers (NSBE), and the National Society of Black Physicists all emerged in the early 1970s. These organizations sought to highlight the research being done by Black scholars in their respective fields, increase the number of Black researchers in STEM, and provide PD workshops to support their success (Davis 2004; Fletcher et al., 2024; Monique & Ross, 2016). In the 2010s as technology evolved and social media became a much more widely used tool to connect people, hashtags such as #BlackandSTEM and #VanguardSTEM were used to build online communities for scientists of color (Adams et al., 2022; DNLee 2014). These communities formed a network of scientists across all STEM subdisciplines and laid the foundation for future affinity groups.

In 2020, the need to strengthen communities of support was amplified by concurrent society-altering events. The COVID-19 pandemic caused higher Black death rates and coincided with frequent murders of Black Americans by the police, sparking global protests and non-stop media coverage (Yancy, 2020; Peeples, 2020). Affinity groups emerged specifically from an incident in New York Central Park in which a white woman called the police on a Black male birdwatcher. This situation led to the formation of an online movement called #BlackBirdersWeek, which highlighted Black people in nature (BBC, 2020). Although people were confined to their homes due to the pandemic, they were able to connect virtually on a global scale via social media and see the positive impact of Black people in the natural space (Babdor 2021). Following #BlackBirdersWeek, there was a cascade of 76 field-specific “Black In ___” weeks that celebrated Black people in various academic disciplines such as #BlackInAstro, #BlackInNeuro, #BlackInCancer, #BlackInMarineScience, #BlackInMicro, #BlackBotanists, #BlackInGenetics, #BlackWomenInCompBio, #BlackInImmuno and #BlackInChem. Colloquially termed “BlackInX” organizations, each group organized their own online conference that increased the visibility of Black researchers, connected members in their community, and furthered the PD of all attendees via community-driven programming (Norton 2020; Gewin 2021). Although the goals of these weeks were to emphasize the work being done by Black scholars and build community amongst them, the majority of the events were not restricted to only Black-identifying individuals. All people, regardless of identity, were invited to learn and grow both personally and professionally (Murray, 2021; Johnson, 2020)

Black In Neuro (BIN) was one of the first of these weeks and began in July 2020. The inaugural #BlackInNeuroWeek was seven themed days that consisted of six panels, a podcast, a journal club, a dance class, and a virtual social (Murray et. al. 2021). Panel topics covered the realities of racism in neuroscience, ethically conducting outreach to marginalized communities without perpetuating further harm, as well as advice for successfully navigating the various stages before and after graduate school. Over 2,000 registrants of all identities attended the live events. The BIN team also created a database of ∼300 Black scholars in neuroscience-related fields that anyone could use to find potential mentors, speakers for events, and research collaborators (Black In Neuro, 2025). After the initial week, the team recognized that this community needed long-term support to continue. In 2021, Black In Neuro grew from a grassroots project into a formalized 501(c)(3) non-profit organization with the mission of diversifying neurosciences. Today, it is a community of over 1,500 Black scholars from more than 40 countries that celebrates and empowers Black scientists and professionals in neuroscience-related fields..

Black In Micro Week emerged within the BlackInX movement in September 2020. 30+ scientists collaborated to launch this online conference that connected people across 49 countries and four social media platforms (Johnson, 2020). Five themed days celebrated the visibility of Black scientists using #BlackInParasitology, #BlackInMycology, #BlackInVirology, #BlackInMicrobiome, and #BlackInBacteriology hashtags to represent sub disciplines in microbiology (Cordy, 2021; Black Microbiologists Association, 2020). Driven by a team composed largely of graduate students and postdocs, this inaugural event was designed with needs of the community and early career scientists in mind. It attracted 2,500 registered participants to engage in discussions with keynote speakers and invited panelists on STEM education, careers in microbiology, public health, community engagement, and the history of Black microbiologists (Donovan-Banfield, 2025). As a result, Black In Micro Week has continued as a recurring celebration, planned and organized by the Black Microbiologists Association (BMA), which formed in 2021 (Taylor, 2021; Black Microbiologists Association, 2020).

In 2025, both BIN and BMA celebrated five years since their emergence. This study represents the first collaboration between both groups, designing a pilot study to strengthen assessments for the potential reuse from the broader BlackInX community. Taken together, BIN and BMA have organized a total of ten hybrid/online conferences, which offer scientific programming, networking, and career development opportunities for the STEM community. Although they focus on different STEM disciplines, both BIN and BMA along with the other BlackInX groups have leveraged community-driven programming to accomplish their goals of increasing the concentration of historically marginalized scientists in their fields, providing access to resources for successfully navigating STEM careers, sharing knowledge of the hidden curriculum, and building supportive communities. To maintain maximum access to this programming, BIN and BMA initially only hosted virtual events with some smaller in-person local meetups. However, as scientific events have shifted back to fully in-person formats after the COVID-19 pandemic, BIN and BMA have begun incorporating professional development (PD) sessions into larger international conferences. Examples of these sessions include *How I Survived Grad School: Perspectives from Black In Neuro* (SfN 2023) and *Fireside Chat - A Needed Talk about Black Scientists in Microbiology* (ASM 2023). As mentioned earlier, the lack of diversity and intentional inclusivity can hinder an attendee’s desire to participate in conference events. Thus, these Black scientist-led community-driven sessions have been cultivated into welcoming spaces where scientists of underrepresented backgrounds, along with interested peers, can connect and grow their professional skills.

### Measuring Outcomes of Community-Driven Programming

There is growing evidence for the influence of community-driven identity-based programming on informal mentoring, professional development, and scientific conference experiences. Research on synchronous online professional development demonstrates that virtual formats can successfully foster community building and reflective learning for graduate students and postdocs when designed intentionally (Hokanson et al., 2019; Skiles et al., 2022). However, the capacity for systematic investigation using qualitative and quantitative evaluation methods has been underserved. Community-driven programming that occurs in-person may have differing perceptions from and impacts on attendees as compared to online/hybrid conferences. There are unique strengths and weaknesses of each; namely that in-person conferences can allow for more informal interactions and personal connections from being in the same physical space whereas hybrid/online allows for maximal participation from people in extensive geographical areas (Foramitti et al. 2021; Niner & Wassermann, 2021). Moreover, sessions at in-person conferences are more expensive as attendees have to pay for conference registration, travel, visas, and lodging whereas hybrid/online can be much cheaper for both the organization and attendees (Sarabipour et al. 2021). Additionally, virtual sessions are extremely reliant on technology working properly, but in-person sessions can pivot much more easily. Thus, this paper assesses the impacts of Black scientist-led community-driven programming at both in-person and hybrid/online scientific conferences. Evaluations of these conference events are imperative to continuously improve programming and allow attendees to have their professional needs met during these sessions. The evaluation measures being assessed include program accessibility, sense of belonging and community, as well as overall conference/event satisfaction.

Previous initiatives have leveraged program evaluation methods to assess outcomes for mentoring and professional development programs in historically marginalized populations. (Flores et al., 2021; Marshall et al. 2022; Moreira et al., 2019). Moreover, perceived belonging and inclusion has been consistently documented to vary by race, ethnicity, gender and sexual orientations in STEM learning spaces (Ong et al., 2011). The present work aims to understand what methodologies can be used to assess outcomes for multi-modal, multi-ethnic and gender inclusive programming for scientific trainees and professionals. Therefore, we aim to investigate the extent to which these experiences can be measured systematically to assess program outcomes and impact on participants. To our knowledge, this is the first cross-organizational evaluation of BlackInX programming. Because no validated instrument existed for this purpose, we developed a survey tailored to these programs’ shared goals and context.

## Methods

### Survey Design and Distribution

To evaluate the impact of BlackInX program events and collaborations, we conducted five post-event surveys following various conferences (Figure 1). Feedback was collected from two events that were held online or as hybrid events: BlackInNeuro (BIN) Week 2023 and BlackInMicro (BIM) Week 2023. In addition, three surveys collected information from BlackInX events that occurred in-person during external conferences: BlackInNeuro at Society for Neuroscience (SfN) in 2023; BMA at American Society for Microbiology (ASM) in 2023; BMA at American Society for Virology (ASV) in 2024. Survey responses were collected anonymously through an online questionnaire in Qualtrics and distributed via event mailing lists, social media, or using QR codes for in-person attendees. A brief description visible before the first survey question stated to participants that this was a self-study to evaluate the programs’ strengths and weaknesses.The surveys measured multiple dimensions, including demographics, accessibility, participant interactions, community engagement, program satisfaction, and personal reflection. Each survey contained both quantitative and qualitative measures, described further below.

**Figure 1.**
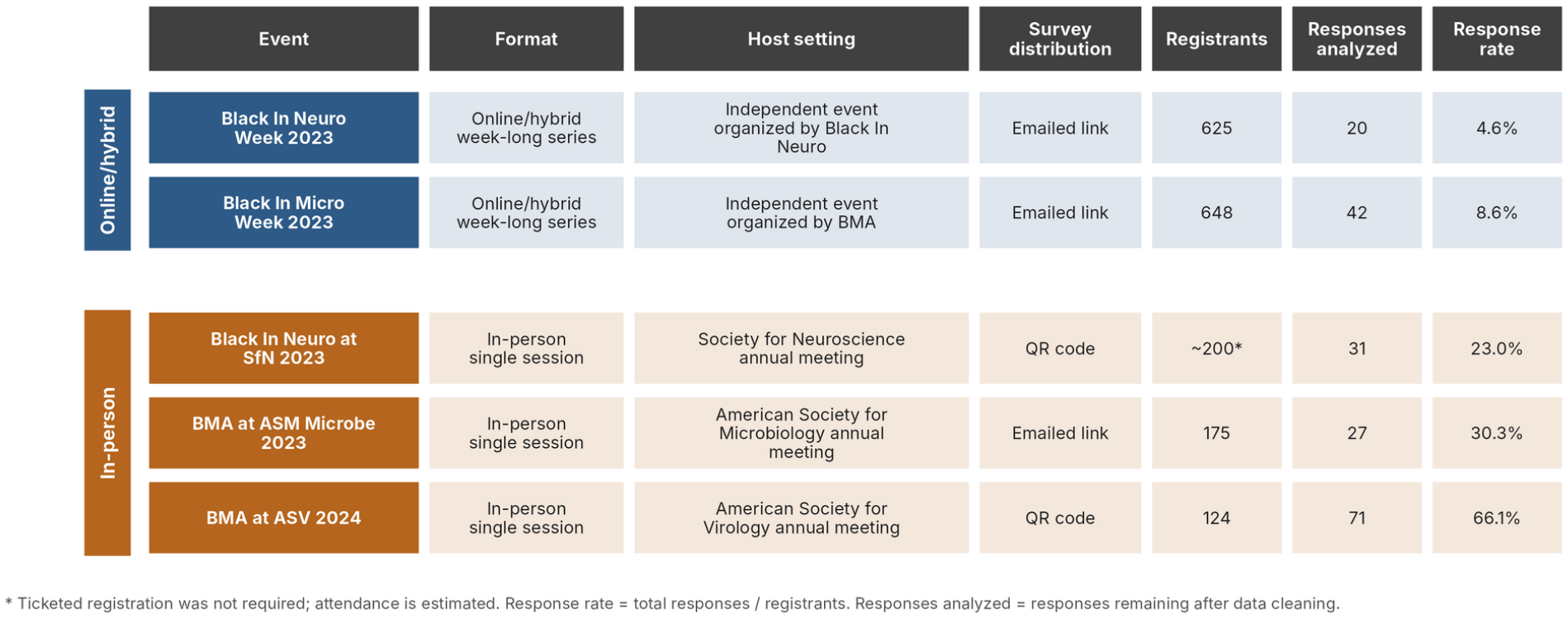
Event details and survey response rates for all hybrid/online and in-person events. Across the two online/hybrid and three in-person events, there were ∼1,772 registrants and 266 survey responses resulting in a 15% total response rate. Symbols: * = ticketed registration not required for attendance, participant numbers are estimated. Response rate is calculated as total responses/all registrants.

### Measures

Eleven Likert-scale items were rated on a 5-point scale (1 = Strongly Disagree to 5 = Strongly Agree; full item wording in Supplementary Table S7). For reporting, the study team grouped items into four conceptual domains based on item content:

*Program Accessibility* captured attendees’ perceptions of how easy it was to take part in the event and how well its format and organization met their needs. It included four indicators: perceived ease of access, event length, inclusiveness, and team responsiveness.

*Belonging & Community* captured perceived social and community gains from attending. It included four indicators: perceived sense of belonging, resource awareness, community connections, and exposure to Black scientists.

*Perceived Value* captured whether attendees viewed the event as valuable for their career development, measured by two indicators (perceived career value and innovation).

*Overall Satisfaction* captured attendees’ global evaluation of the event. It included two indicators: overall satisfaction and likelihood to recommend.

Each item was analyzed as a single-item indicator, and no composite scores were computed. Exploratory reliability analysis is reported in Supplementary Table S2.

Additionally, there were seven non-Likert-scale measurements on the survey. These included *Change in Knowledge* (equity & inclusion) and *Pursue an Opportunity* (five indicators: training, funding, employment, exploration, not listed*). Impact on Networking* captured self-reported opportunities for collaboration, speaking invitations, keeping in touch with colleagues, or meeting someone to learn more about their work, or meeting someone to share their work with.

### Quantitative Data Analysis

Data cleaning included removal of surveys that contained all blank answers (no responses). Both complete and incomplete responses were included in the dataset: any surveys with at least one non-demographic question answered. The survey consisted of four demographic questions (see Table 1), with specific categories selected and refined based on feedback from BlackInX members. Additional questions assessed opportunity pursuit intentions (4 items with Yes/No/Maybe/Does not apply response options: applying for academic programs, funding, jobs, and feeling empowered to explore opportunities), networking intentions (multiple selection: collaborate, invite to speak, keep in touch, learn about others’ work, discuss own work), and perceived innovation (Yes/No/Maybe/Does not apply response option). Responses of “6” (indicating non-attendance) were treated as missing data and excluded from analyses. Comparative analyses were conducted to assess differences in satisfaction, networking indicators, and perceived inclusiveness across event types.

**Table 1.**
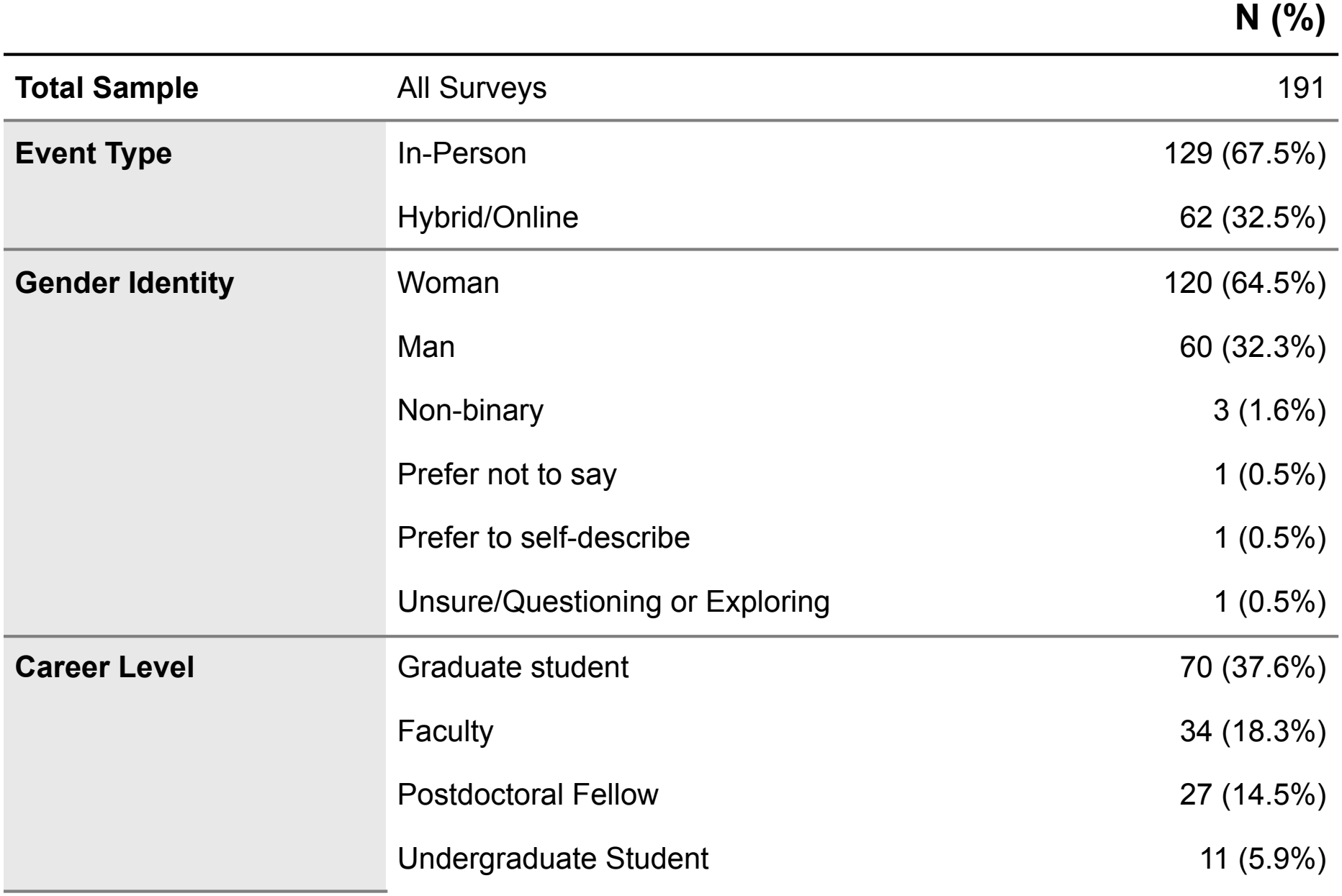
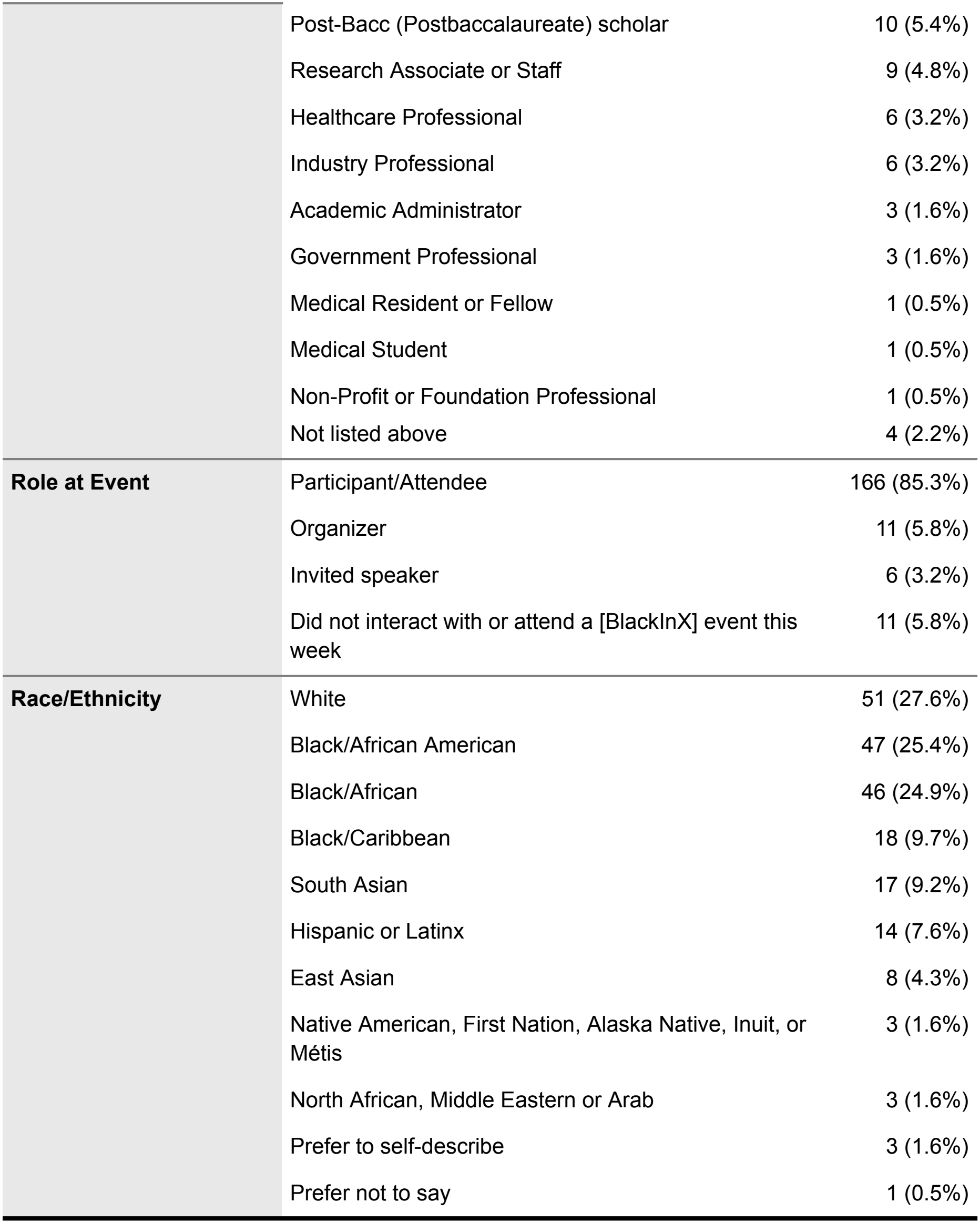
Demographics of Survey Participants. Reported for post-survey participants across all events (n = 191). Respondents could select multiple race/ethnicity categories; percentages may sum to >100%.

|  |  | **N (%)** |
|---|---|---|
| **Total Sample** | All Surveys | 191 |
| **Event Type** | In-Person | 129 (67.5%) |
|  | Hybrid/Online | 62 (32.5%) |
| **Gender Identity** | Woman | 120 (64.5%) |
|  | Man | 60 (32.3%) |
|  | Non-binary | 3 (1.6%) |
|  | Prefer not to say | 1 (0.5%) |
|  | Prefer to self-describe | 1 (0.5%) |
|  | Unsure/Questioning or Exploring | 1 (0.5%) |
| **Career Level** | Graduate student | 70 (37.6%) |
|  | Faculty | 34 (18.3%) |
|  | Postdoctoral Fellow | 27 (14.5%) |
|  | Undergraduate Student | 11 (5.9%) |
|  | Post-Bacc (Postbaccalaureate) scholar | 10 (5.4%) |
|  | Research Associate or Staff | 9 (4.8%) |
|  | Healthcare Professional | 6 (3.2%) |
|  | Industry Professional | 6 (3.2%) |
|  | Academic Administrator | 3 (1.6%) |
|  | Government Professional | 3 (1.6%) |
|  | Medical Resident or Fellow | 1 (0.5%) |
|  | Medical Student | 1 (0.5%) |
|  | Non-Profit or Foundation Professional | 1 (0.5%) |
|  | Not listed above | 4 (2.2%) |
| **Role at Event** | Participant/Attendee | 166 (85.3%) |
|  | Organizer | 11 (5.8%) |
|  | Invited speaker | 6 (3.2%) |
|  | Did not interact with or attend a [BlackInX] event this week | 11 (5.8%) |
| **Race/Ethnicity** | White | 51 (27.6%) |
|  | Black/African American | 47 (25.4%) |
|  | Black/African | 46 (24.9%) |
|  | Black/Caribbean | 18 (9.7%) |
|  | South Asian | 17 (9.2%) |
|  | Hispanic or Latinx | 14 (7.6%) |
|  | East Asian | 8 (4.3%) |
|  | Native American, First Nation, Alaska Native, Inuit, or Métis | 3 (1.6%) |
|  | North African, Middle Eastern or Arab | 3 (1.6%) |
|  | Prefer to self-describe | 3 (1.6%) |
|  | Prefer not to say | 1 (0.5%) |

Respondents could select multiple race/ethnicity categories. To meet the independence assumption of the statistical tests, race/ethnicity was analyzed at the person level so that each respondent contributed to only one group. Respondents selecting a single category were assigned to that category, and those selecting two or more categories (n = 22 of 185) were grouped as “Multiple identities selected.” Six groups with at least 10 respondents were included in statistical tests: Black/African, Black/African American, Hispanic or Latinx, South Asian, White (European descent), and Multiple identities selected. Smaller groups, including Black/Caribbean, East Asian, and Indigenous respondents, were reported descriptively but excluded from inferential tests. A secondary person-level analysis distinguished Black diaspora identities (Black/African, Black/African American, Black with another identity, and respondents who did not identify as Black; Black/Caribbean and multiple Black diaspora identities had fewer than 10 respondents each and were reported descriptively; Supplementary Table S4).

Survey responses were analyzed using R statistical software (version 4.4.1). Descriptive statistics, including means, standard deviations, and frequency distributions, were calculated for all indicator measures. Independent samples t-tests (Welch’s t-test, which does not assume equal variances) were conducted to compare Hybrid/Online events versus In-Person events across Likert-scale measures. Cohen’s d effect sizes were calculated to assess the magnitude of differences (e.g. 0.2 = small, 0.5 = medium, 0.8 = large effect). Statistical significance was set at α = .05. Because 11 indicators were tested, p values within each family of tests were adjusted with the Benjamini-Hochberg false discovery rate (FDR) procedure and are reported as q values. Group means are reported with 95% percentile bootstrap confidence intervals (2,000 resamples), and Mann-Whitney tests were run as a rank-based robustness check. Race/ethnicity groups were compared with one-way ANOVA (η² with 95% CI), with Welch’s ANOVA and Kruskal-Wallis tests as robustness checks, Tukey-adjusted pairwise comparisons, and a model adjusting for event attended. Consistency of items within each domain was examined with Spearman correlations and Cronbach’s α. For networking intentions, which allowed multiple selections, descriptive statistics (percentages) were calculated for each networking type by event category.

### Qualitative Data Analysis

To assess overall program satisfaction, two open-ended questions were included at the end of the survey. This was chosen to center the voices of community members, as well as reduce bias, by not limiting the range of possible responses. Participants were asked to describe their overall experience, “How would you describe your experience interacting with [BlackInX] during [conference]?” Additional feedback was collected for “Is there anything we could improve?”. An inductive analysis was conducted, identifying recurring patterns in open-ended responses. Themes were compared descriptively across hybrid/online and in-person events to identify experiences common to both formats and those unique to each. Because these formats also differed in duration and conference context, differences in themes may reflect the overall event format rather than modality alone.

For this pilot study, we implemented a two-phase sequential analysis approach combining collaborative exploratory analysis with systematic coding validation. Internal evaluation was completed by BIN or BMA board members experienced in program evaluation or STEM education assessment. **Phase 1: Exploratory Thematic Analysis.** Responses for each question were visualized in MURAL. Two BIN researchers (A.J.D. and V.P.M.) independently reviewed all open-ended responses and collaboratively developed an inductive approach. Participant responses were first grouped by event (e.g., BlackInNeuro week, BlackInMicro week, SfN, ASV, ASM). Recurring patterns were identified and similar comments grouped together into themes. To resolve any disagreements, A.J.D. and V.P.M. met once to discuss and agree on final themes utilized. Themes were discussed and refined iteratively until consensus was reached. Each participant’s response was assigned to one theme. **Phase 2: Confirmatory Thematic Coding.** A third researcher (N.P., a BMA board member) developed an initial codebook by assigning each previously identified theme as a code or subcode. Definitions were written for each, to ensure consistency during coding. To revise and finalize the codebook, 10% of participant responses were viewed individually by one coder (N.P.) using MURAL. As a result, new codes or subcodes were added and definitions updated to provide clarity. During manual coding, N.P. viewed all free-text responses using MAXQDA data analysis software. Multiple codes or subcodes were frequently assigned: one or more for different parts of a participant’s response. To group results by survey question, the subcode co-occurrences were identified based on intersection within a segment. To do so, the Code Relations Browser tool in MAXQDA was utilized. In the absence of a second coder, the researchers met to reach consensus on the codes and subcodes utilized. This occurred at two key timepoints: all three researchers met once during the junction between Phase 1 and Phase 2. Separately, 1 BIN and 1 BMA researcher (V.P.M. and N.P.) met at the end of Phase 2, to review and finalize the codebook.

### Ethics Statement

The IRB protocol (#23-1458) for this study involving human participants was reviewed by the Office of Human Research Ethics and determined as Non Biomedical NHSR. Participants were informed about the study via email or as advertised during conference events. All participation was voluntary.

## Results

The greatest number of responses were collected for in-person Black Microbiologists Association (BMA) events, particularly the gathering at ASV (Figure 1). Graduate students comprised the largest career stage among respondents (Table 1). For gender, women represented the majority of participants across all events . The majority of responses were collected from people that self-identified as Black African, Black African-American, and White (Figure 2). After data cleaning, 191 surveys remained, of which 170 respondents answered at least one Likert-scale item. This examined participant views on program satisfaction, perceived value, impact on networking, belonging and community, program accessibility, change in knowledge, and likelihood to pursue an opportunity (see Supplementary Table S7 for all survey items). All ratings were positive (item means between 3.87 and 4.78 on a 5-point scale; Supplementary Table S1), with some differences noted (see Figure 3, Supplementary Table S8). Focusing on career stage, no significant differences emerged between students (n = 92) or professionals (n = 90) across any outcome measures (all p > .05). Both groups reported similar levels of satisfaction (M = 4.51 for both), likelihood to recommend (Students: M = 4.74, Professionals: M = 4.80, p = .504), and inclusivity (Students: M = 4.46, Professionals: M = 4.45, p = .946). Professionals rated career exposure slightly higher (M = 4.36 vs 4.11, p = .148).

**Figure 2.**
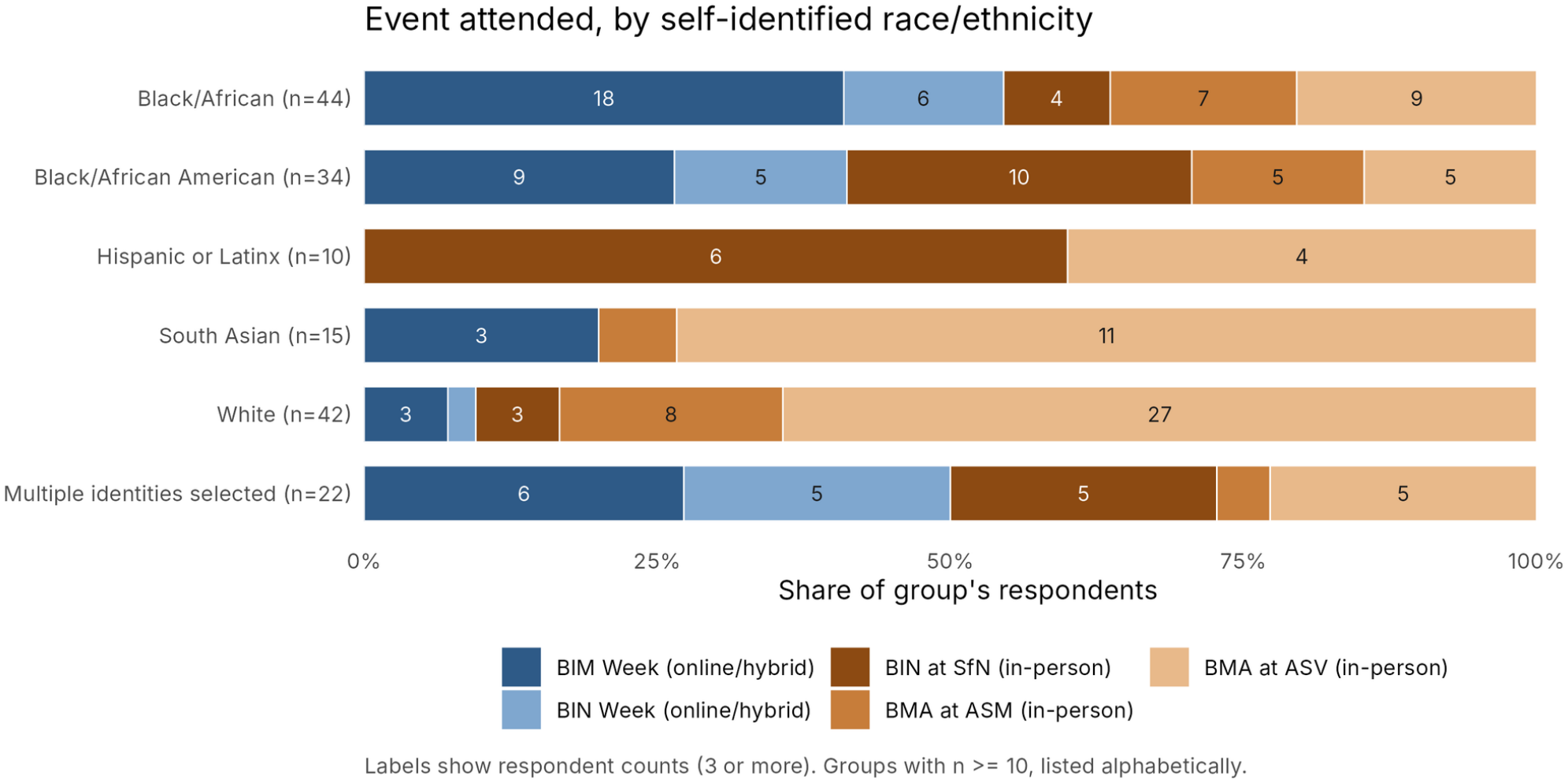
Race/ethnicity data by event. Self-reported race/ethnic identity of the attendees that took the survey. Groups with fewer than 10 respondents overall are not shown.

**Figure 3.**
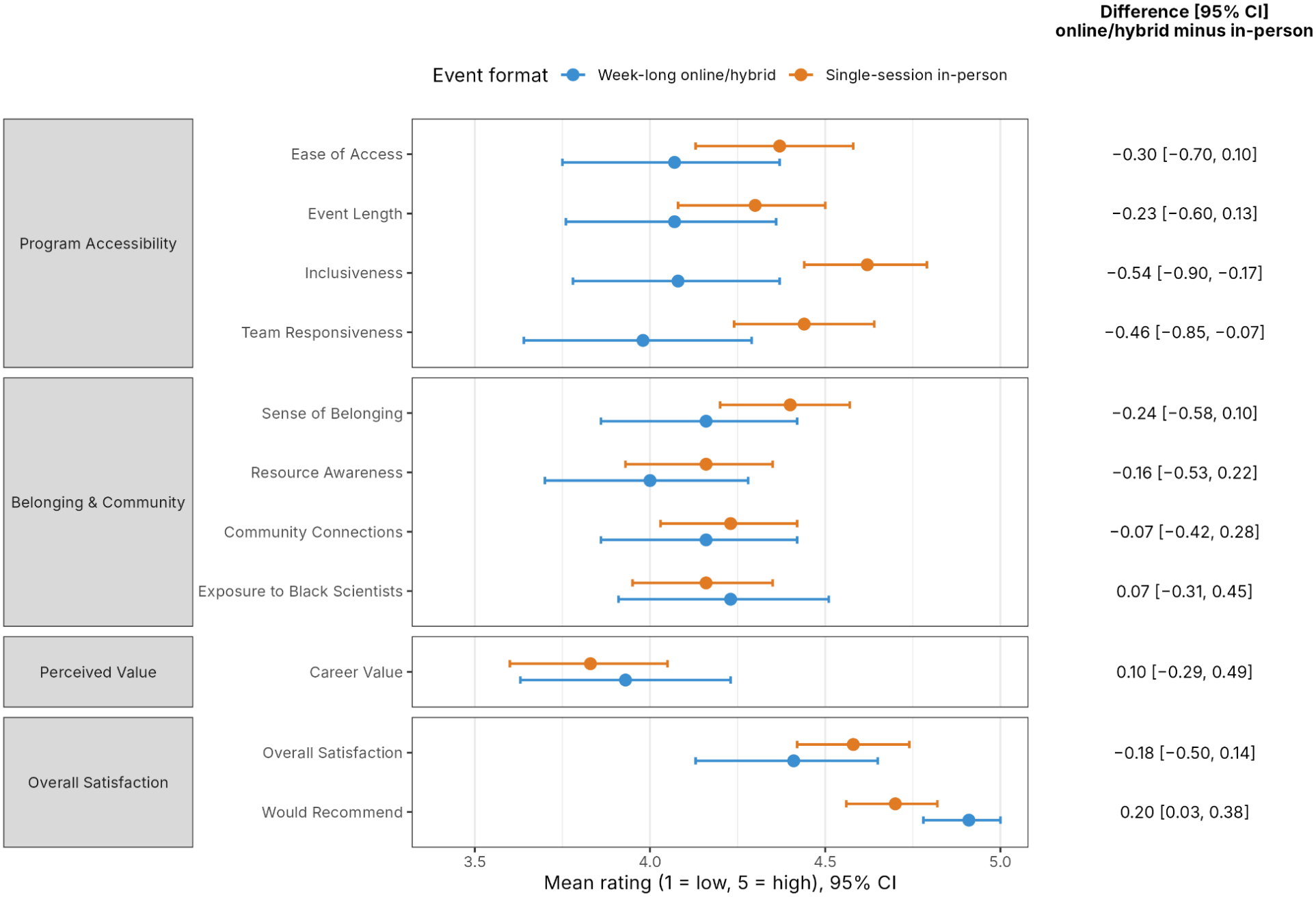
Participant ratings by event format across all outcome domains. Points show mean ratings for week-long online/hybrid events (blue) and single-session in-person events (orange); error bars show 95% percentile bootstrap confidence intervals (2,000 resamples). The horizontal axis begins at 3.4 to show differences near the top of the scale. The right column gives the mean difference (online/hybrid minus in-person) with its 95% confidence interval from a Welch t-test; negative values indicate higher in-person ratings. Formats also differed in duration, programming structure, and conference context, so differences cannot be attributed to modality alone. After false discovery rate correction across the 11 indicators, only inclusiveness differed between formats (Supplementary Table S8).

### Self-Reported Participant Gains and Opportunities

Descriptive analyses indicated high rates of positive responses across both event types for categorical indicators. For innovation and insight, 76% of hybrid/online and 78% of in-person respondents reported gaining new knowledge or perspectives from the event. Networking intentions were comparable across modalities: keeping in touch (73% hybrid/online, 76% in-person), learning about others’ work (79%, 81%), discussing own work (68%, 71%), collaborating (57%, 62%), and inviting to speak (45%, 47%). Opportunity pursuit showed similar patterns: feeling empowered to explore opportunities (61%, 62%), applying for funding (36%, 43%), academic programs (29%, 36%), and jobs (24%, 36%). Opportunity pursuit variables showed comparable rates across modalities, with 36-62% of respondents reporting they had applied or felt empowered to pursue academic programs, funding, or career opportunities. However, small sample sizes, distributions heavily skewed toward positive responses, and predominance of “Does not apply” responses precluded formal statistical testing.

### Career Stage Analysis

No significant differences emerged between students (n = 92) and professionals (n = 90) across any outcome measures (all p > .05), suggesting BlackInX programming serves both early-career and established scientists effectively. Both groups reported similar levels of satisfaction (M = 4.51 for both), likelihood to recommend (students: M = 4.74, professionals: M = 4.80, p = .504), and inclusivity (students: M = 4.46, professionals: M = 4.45, p = .946). Professionals rated career exposure slightly higher (M = 4.36 vs M = 4.11, p = .148).

### Comparing Hybrid/Online and In-Person Events

Before correction for multiple comparisons, In-Person events received higher ratings for inclusiveness (p = .004, d = -0.52 [-0.86, -0.19]) and team responsiveness (p = .021, d = -0.42 [-0.75, -0.08]), while Hybrid/Online events received higher ratings for likelihood to recommend (p = .022, d = 0.34 [0.01, 0.67]). After FDR correction across the 11 indicators, only the inclusiveness difference remained (q = .048; team responsiveness and likelihood to recommend, both q = .079; Supplementary Table S8). No significant differences emerged for Career Value, t(113.1) = 0.51, p = .612, or Exposure to Black Scientists, t(105.7) = 0.36, p = .720.

### Race/Ethnicity Analysis

Ratings were positive across race/ethnicity groups, with group means between 4.33 and 5.00 for overall satisfaction and likelihood to recommend, and no differences on these indicators (Figure 4). Analyses were conducted at the person level, so each respondent was counted once, and included six groups with at least 10 respondents: Black/African, Black/African American, Hispanic or Latinx, South Asian, White, and Multiple identities selected.

**Figure 4.**
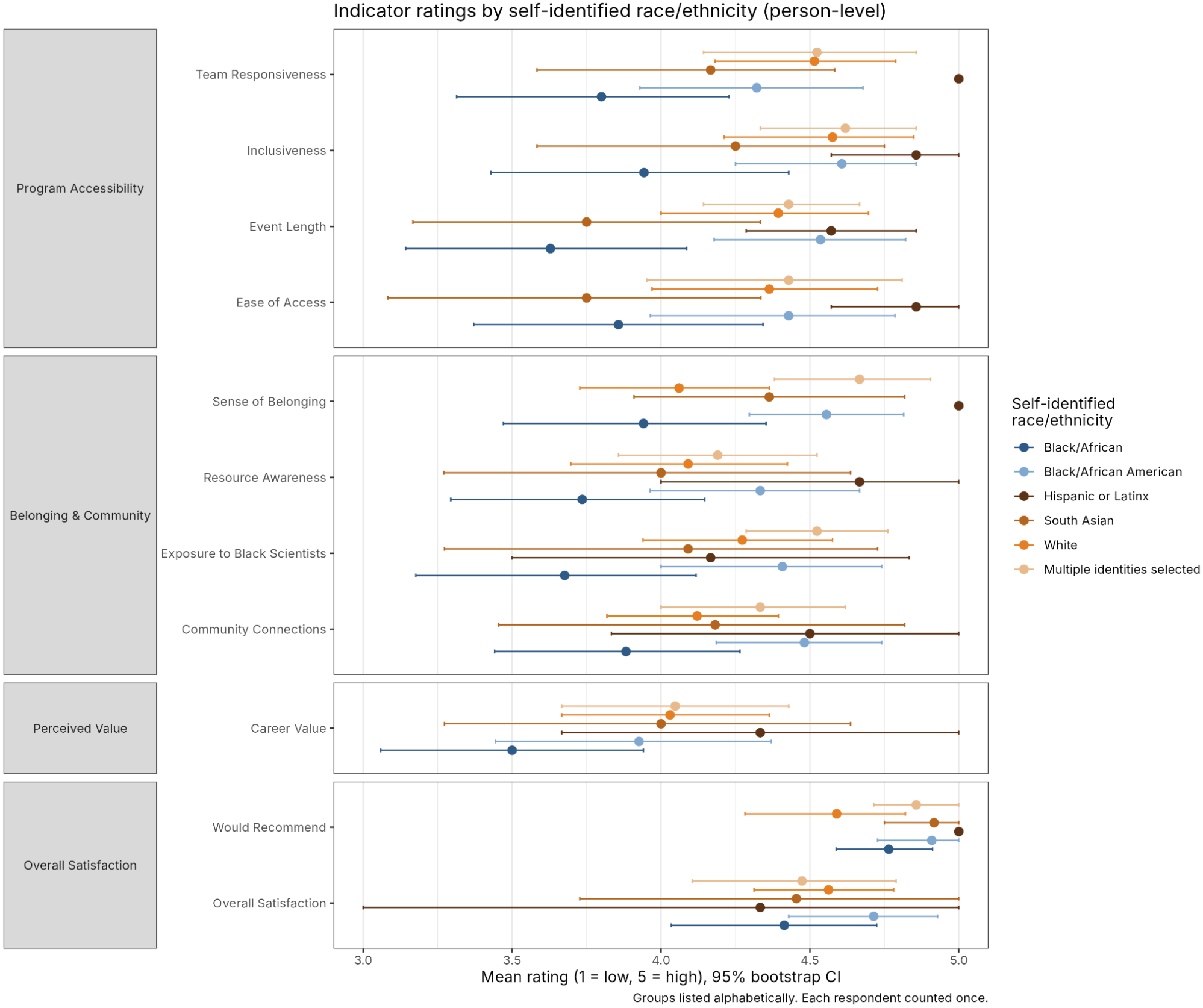
Indicator ratings by self-identified race/ethnicity. Points show mean ratings and error bars show 95% bootstrap confidence intervals. Each respondent is counted once; respondents selecting two or more categories are grouped as “Multiple identities selected.” Groups with fewer than 10 respondents overall are not shown; because of item-level missing responses, some groups have smaller numbers per indicator (see Supplementary Table S10). Groups are listed alphabetically, and order does not imply ranking. Points without visible intervals indicate that all respondents in that group gave the same rating. After false discovery rate correction, ratings differed by group only for event length, and this difference did not remain after adjusting for event attended (see Supplementary Tables S9 and S6).

After false discovery rate (FDR) correction across the 11 indicators, perceived event length differed across groups (F(5,130) = 3.71, q = .039, η² = .13, 95% CI [.02, .21]); inclusiveness, sense of belonging, team responsiveness, and exposure to Black scientists did not reach the corrected threshold (q = .088 to .143). On these indicators, Black/African respondents reported lower average ratings (e.g., event length M = 3.63, 95% CI [3.14, 4.09]; inclusiveness M = 3.94 [3.43, 4.43]) than most other groups, although confidence intervals were wide and overlapped for several comparisons (Supplementary Tables S10 and S5). South Asian respondents also reported lower average ratings for event length (M = 3.75 [3.17, 4.33]).

The event length finding remained significant with the Kruskal-Wallis test (q = .036) but not with Welch’s ANOVA (q = .086; Supplementary Table S9). A secondary person-level analysis distinguishing Black diaspora identities showed a similar pattern (Supplementary Table S4). After adjusting for event attended, no indicator differed across groups (event length q = .150; Supplementary Table S6), indicating that much of the observed variation reflects differences in which events respondents attended. Given modest subgroup sizes and ratings concentrated near the scale maximum, these comparisons should be interpreted as exploratory.

### Qualitative Results

#### Emerging Themes for Participant Experiences

When asked “How would you describe your experience interacting with [BlackInX] during [conference]?” 102 participants responded. Overall, 10 general themes are observed (Table 2). Of these, “positive sentiment” and “gained knowledge” occur in highest abundance across all event types. An additional 108 responses are collected for “Is there anything we could improve?” Most of these represent new topics, with only 4 out of 16 themes in common with the previous question (Table 3). Compared across all suggestions, in-person events show a higher number of brief, positive comments (7 participants). Whereas, hybrid/online events show “scheduling and timing” as commonly recommended to improve. Representative quotes are visible for each theme (Table 4). In addition to the thematic categories identified, there were a few cases of singular responses (n=1) that were not assigned to any theme. These related to shortening the length of the survey, having more venue space, tailoring the event to first-time attendees, and a concern about the unintended consequences of working within anti-Black racist systems.

**Table 2.** Inductive Themes Describing Overall Experience. Results shown for free-text responses to “How would you describe your experience interacting with [BlackInX] during [conference]?

| **Theme** | Hybrid/Online | In-Person | Overall |
|---|---|---|---|
| positive sentiment | 14 | 20 | 34 |
| community/representation | 9 | 9 | 18 |
| barriers to attend | 3 | 2 | 5 |
| gained knowledge | 10 | 11 | 21 |
| tech issues and support | 3 | 0 | 3 |
| presenters and speakers | 1 | 0 | 1 |
| collaborative environment | 0 | 8 | 8 |
| event facilitation | 0 | 4 | 4 |
| concerns about unintended consequences | 1 | 0 | 1 |
| neutral sentiment | 0 | 7 | 7 |
| **Total** | **41** | **61** | **102** |

**Table 3.** Inductive Themes Representing Suggestions for Improvement. Results shown for free-text responses to “Is there anything we could improve?”

|  | **Individual Participant Responses** |  |  |
| **Theme** | Hybrid/Online | In-Person | Overall |
|---|---|---|---|
| positive sentiment | 0 | 7 | 7 |
| increased representation | 2 | 2 | 4 |
| tech issues and support | 6 | 0 | 6 |
| event facilitation | 3 | 2 | 5 |
| interactive environment | 1 | 0 | 1 |
| survey length | 0 | 1 | 1 |
| scheduling and timing | 5 | 2 | 7 |
| educational | 0 | 2 | 2 |
| global and pan-african inclusion | 0 | 1 | 1 |
| publicizing events | 1 | 2 | 3 |
| future events | 3 | 3 | 6 |
| career development opportunities | 4 | 0 | 4 |
| social opportunities | 3 | 0 | 3 |
| venue | 0 | 1 | 1 |
| tailoring to first time attendees | 1 | 0 | 1 |
| communication | 2 | 0 | 2 |
| **Total** | **31** | **23** | **54** |

**Table 4.** Representative quotes from program participants. Free-text responses are shown, categorized by theme(Symbol: * = limited data, all available quotes are shown).

|  |  |
|---|---|
| **Positive Sentiment** | "It was a great experience!"<br>"Excellent!"<br>"We need more of these events!"<br>“It made applying for initiatives seem less scary!”<br>“Fantastic and productive” |
| **Neutral Sentiment** | "Good"“Nice”<br>“Goodness” |
| **Gained Knowledge** | “Enlightening. I learnt methodologies from the presentations made that I didn't know much about”<br>“Great experience. I am not a student. I am a mid-career faculty (Associate Professor). However, I am so happy I came, I learned so much!” “Pleasant, informative and necessary”<br>"Informative and thought-provoking"<br>“It was fun and insightful. Exposed me to ideas that could be used to organize [science] meetups” |
| **Community/Representation** | "It was amazing to be surrounded by so many Black successful scientists"<br>"Inspiring! Seeing all the Black men and women attendees/speakers really warmed my heart to the future of science in the Black community. The conversations and connections I was able to make throughout the week were more than what I expected."<br>"While I learned of the struggles a lot of us have to deal with, it was reassuring to have community and see how everyone overcomes them or how we can support each other." |
| **Collaborative Environment** | "Very welcoming and collaborative environment"<br>"Everyone was approachable and encouraged open dialogue in a safe space"<br>“Lovely! They were very encouraging of all ideas and made the space so welcoming”“Very interactive instead of just a person presenting” |
| **Global and Pan-African Inclusion\*** | "Broader international context"<br>"Would encourage that we be e more welcoming to non African-Americans that identify as blacks" |
| **Increased Representation\*** | “Invite all stages of scientists. Make sure a few 65+ Black microbiologists are there as well.”<br>"I understand why the focus on black community but of course there are other minority groups too"<br>“Invite more faculty to discuss their experience”<br>“More inclusive, and more organized in term of technicalities” |
| **Event Facilitation** | "Amazing level of facilitating activities and networking among the audience members. Most interactive session I've been to."<br>"More time for in-group discussions at the …session"<br>“Number of presentations should increase in future conferences”<br>“Should host a workshop EVERY year at [conference]. Incredible insight, participant sharing, an stellar facilitation” |
| **Publicity\*** | “In a next event, I hope you look out for blacks outside those in Africa that attend conferences, unless for those of us who chanced on you on Twitter, many are not aware of your existence.”<br>“More awareness and provision”<br>“More visibility” |
| **Scheduling/Timing** | "The time zones for virtual events"<br>"Timing overlapped with other talks so I unfortunately missed most of it"<br>"More time for the events"<br>“A larger variation in times of events” |
| **Tech Issues/Support** | "Troubleshooting tech with the presenters prior to prevent issues"<br>"The [conference] app was frustrating"<br>“Appreciate the admin for coming through for me because of the technical issue”<br>“Access or links to events” |
| **Future Events** | “It would be nice to have an event for black faculty.”<br>“I would’ve enjoyed another session of some kind outside of the professional development session, maybe just highlighting projects from black leaders”<br>"Future educational programming including discussing the history of anti-Blackness globally"<br>“I would enjoy seeing/hearing more "history of" celebrating folks from marginalized populations who should be recognized for their accomplishments” |
| **Social Opportunities\*** | “Finding more socialization friendly venues (the one we went to was packed and pretty loud)”<br>“I do wish there was more time for us to talk to members that may not be in our area (virtual social hour)”<br>“I would like to celebrate in person meeting with members of Latin American countries.” |
| **Career Development\*** | “Add people, companies, organizations, etc...that are actively recruiting”<br>“It would be nice to know about a SIG [special interest group] for scholars who are not in [my] field… to collaborate to create possible interdisciplinary studies or projects” |
| **No Feedback** | "None"<br>"Nothing I can think of"<br>“N/A” |

#### Development of a Codebook for BlackInX Programming

To identify how multiple themes may contribute to a person’s individual experience, manual coding examined smaller text segments from each response. This includes 298 coded text segments containing descriptive information. The final codebook contains 7 codes: Emotion, Identity, Education and Training, Participation, Programming, Values, and No Comment. Based on these groupings, data is further stratified into 49 subcodes (Table 5). Overall, conference attendees use Participation subcodes at the highest frequency (Figure 5). This accounts for 24.6% of all coded segments. Compared to remaining data, Emotion and Programming are observed at moderately high frequencies (11.96% and 13.77%). To organize feedback into groups that inform future event design, the most frequent subcodes were identified for each open-ended survey question. To describe their overall experience, for example, participants commonly use words coded as: positive (17 occurrences), knowledge (16), joyful (10), engaging (8), and connecting (7). However, to provide suggestions for improvement, the most frequent subcodes are: logistic (12) and schedule (11). For these suggestions, other subcodes appear at rates similar to each other. This includes: career, connecting, communication, future events, knowledge, nationality, organizer, publicity, race_ethnicity, and well-handled (∼4.5 occurrences per subcode).

**Figure 5.**
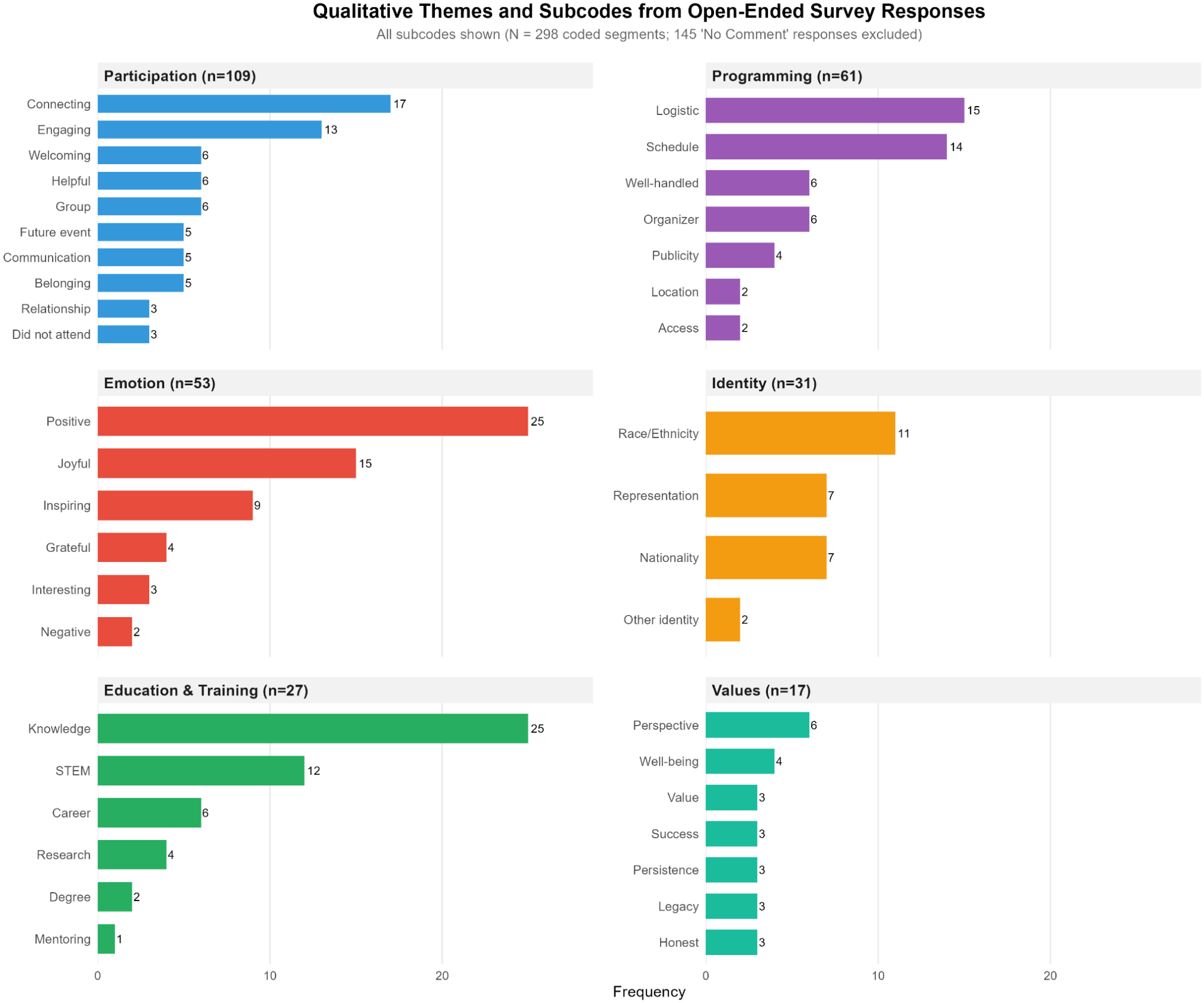
Frequencies of codes across the full qualitative dataset. All subcodes are shown (n=296), with the exclusion of “No Comment” responses (n=145).

**Table 5.** Complete codebook for BlackInX participant responses. Data structure shows 7 codes and their component subcodes, with all code definitions.

|  |  |  |
|---|---|---|
| **Emotion** | ***positive*** | A brief comment expressing a positive emotion. Note: this subcode is used on its own, when others do not apply |
|  | ***negative*** | Expressed a negative emotion in at least part of their response |
|  | ***neutral*** | Expressed an emotion not overly positive or negative, with no additional details |
|  | ***grateful*** | Expressed appreciation |
|  | ***helpful*** | Described as helpful, encouraging, or supportive |
|  | ***easy*** | At least part of the experience is described as easy |
|  | ***difficult*** | At least part of the experience is described as difficult |
|  | ***honest*** | Described conversations and interactions as open, honest or candid |
| **Identity** | ***inspiring*** | Mentioned inspiration; expressed increased motivation or confidence to pursue an activity |
|  | ***representation*** | Mentioned visibility or participation of scientists underrepresented in their field |
|  | ***nationality*** | Referred to a specific nation or country of origin |
|  | ***location*** | Referred to a geographic region (e.g., a city or the west coast) |
|  | ***race_ethnicity*** | Mentioned race or ethnicity |
| **Education & Training** | ***degree*** | Referenced a major, degree, or training program |
|  | ***STEM*** | Mentioned a discipline or field in science, technology, engineering, or math |
|  | ***research*** | Mentioned a research experience or research interests |
|  | ***mentoring*** | Described a mentoring relationship or mentioned mentor, mentee |
|  | ***career*** | Described career progression, a career stage, or access to career opportunities |
|  | ***funding*** | Mentioned a grant, fellowship, or other type of financial support |
| **Participation** | ***group*** | Referenced a community, team, or being surrounded by people |
|  | ***new*** | Described a new idea, feeling, or experience |
|  | ***welcoming*** | Described an inviting or welcoming environment |
|  | ***belonging*** | Mentioned or described belonging and inclusion; may mention 'all, everyone' |
|  | ***engaging*** | Described feeling engaged or a desire to stay engaged further |
|  | ***connecting*** | Mentioned connecting to others at the event, including interacting, listening, or discussing |
|  | ***interesting*** | Described the event as interesting |
|  | ***joyful*** | Mentioned enjoying their experience or described their own enjoyment (i.e., it was great, it was fun) |
|  | ***value*** | Described as valuable or worth attending; expressed the need for this event (i.e., this is necessary) |
|  | ***perspective*** | Described a change in opinion, awareness, or interest |
|  | ***knowledge*** | Described as insightful or described an experience learning something |
|  | ***relationship*** | Mentioned a type of relationship (i.e., friendship) |
| **Programming** | ***organizer*** | Mentioned the event organizer(s) or facilitator(s) |
|  | ***logistic*** | Commented on software app or tool, room format, instructions |
|  | ***schedule*** | Commented on date or timing of the event |
|  | ***publicity*** | Commented on how the event was advertised |
|  | ***communication*** | Mentioned a specific type of written or verbal communication |
|  | ***access*** | Described their own ability to access or participate |
|  | ***well-handled*** | Described a strength in the program, organizers, or a specific approach |
|  | ***future event*** | Suggested a specific topic or event for the future |
| **Values** | ***legacy*** | Described sharing pieces of history or stories being celebrated and passed between generations |
|  | ***success*** | Related to success, leadership, or accomplishment |
|  | ***progress*** | Mentioned advancing progress in STEM or the future of STEM |
|  | ***persistence*** | Mentioned resilience or described persisting in STEM |
|  | ***well-being*** | Discussed healing, cognitive load, or mental health |
| **No Comment** | ***unclear*** | Comment appears off-topic or did not answer the question |
|  | ***no suggestion*** | Participant expressed that there is no need for improvement |
|  | ***did not attend*** | Participant mentioned missing or not attending the event |
|  | ***none NA*** | Participant only responded with 'none', 'n/a', or 'not applicable' |
|  | ***blank*** | No response was provided |

## Discussion

While BlackInX events are organized and led by Black scientists, our findings suggest that community-driven programming creates inclusive conference experiences that benefit attendees across several racial and ethnic backgrounds. We developed survey tools for evaluating BlackInX programming events that were implemented across five events in different formats. There were no differences in perceived belonging and community for hybrid/online vs. in-person sessions, which indicates program experience can be consistent across modality for these measures. Of the differences between conference formats, only inclusiveness remained after correction for multiple comparisons. This is the first research study providing systematic evaluation of conference experience and belonging at Black In Neuro and Black In Micro/BMA events, with potential for future growth and expansion to other conferences. Because these findings reflect attendee-reported perceptions from a post-event survey without a comparison group, they describe perceived benefits of the programming.

Previous studies have used qualitative and quantitative mixed methods to examine the subjective experiences and observed program outcomes for trainees, professionals, and students in STEM disciplines (Bhatnagar et al., 2014; Braun & Clarke, 2019; Wendt et al., 2019) . Additional prior studies have identified peer and informal mentoring, knowledge sharing, collaboration opportunities, sense of belonging and community as key predictors in retention and professional development for historically marginalized scientists (Moreira et al., 2019; Segarra et al., 2019). Identity-centered and community-driven programming has emerged as a critical intervention for addressing persistent diversity challenges in STEM fields. Program evaluations such as the Research in Academic Pediatrics Initiative on Diversity (RAPID) demonstrate that culturally affirming mentorship and professional development can substantially improve career outcomes for historically marginalized scholars, including higher publication rates, increased grant success, and greater confidence in academic spaces (Flores et al., 2021). This study extends these findings to scientific conference settings and specifically the role of community-driven programming led by BlackInX scientists.

### Impact on STEM Community Members

Consistent with membership demographics for BIN and BMA, graduate students comprised the largest career stage and women comprised the largest gender demographic among survey respondents (Black In Neuro, 2023, 2024; Donovan-Banfield, 2025). The majority of survey responses were obtained from one in-person event hosted by BMA at ASV. This is likely a result of survey distribution logistics. The method of participants accessing the survey varied between events. For example, QR codes were presented at the in-person events at ASV and SfN, whereas other surveys were emailed via anonymous post-event links. Accessing surveys online, either on social media or via email, may have been more accessible for respondents to complete the survey (Fan & Yan 2010). Despite the predominance of graduate students, the career stage did not significantly differentiate participants’ experiences. Both students and professionals reported comparable satisfaction, belonging, and inclusivity ratings, suggesting BlackInX programming successfully addresses professional development needs across career trajectories.

Black respondents, who comprised the majority of participants, reported substantial gains in belonging, community connection, and professional development. Importantly, attendees from other racial and ethnic groups, including White, South and East Asian, and Hispanic/Latinx scientists, also rated their experiences positively, suggesting that culturally-specific programming has value beyond its primary community. However, it is necessary to note that the Black experience is not a monolith as evidenced by variation within subcategories of the Black ethnic groups. Specifically, Black/African participants reported lower average ratings than most other groups, particularly for event length and inclusiveness; after adjusting for event attended, no indicator continued to differ, and Black/Caribbean attendees were too few (n = 8) to include in statistical tests. The subsequent free response questions were helpful in discovering novel thoughts and suggestions. For example, open-ended responses provided additional insight on ways to increase participation from Black/African attendees. Black scientists in the United States (U.S.) include African Americans, African immigrants, Caribbean immigrants, Afro-Latinx individuals, and multiracial Black scientists, each navigating distinct cultural contexts and experiences with racism (Malcom & Malcom, 2011). The findings suggest that if BlackInX programming centers African American cultural references or U.S.-specific contexts without attending to diaspora diversity, Black participants from varying ethnic groups may feel less included. This highlights the need for tailored or differentiated programming such as diaspora-specific tracks, varied scheduling to accommodate international time zones, and multiple cultural framing approaches.

### Producing a Codebook for Black-Identity Community Driven Programming

Qualitative methods allowed us to create a novel codebook for BlackInX programming. The qualitative themes that arose most frequently were related to Participation, Programming, and Emotion. Importantly, the Participation category had the highest number of responses (36% of all text analyzed). Therefore, when given the opportunity to say anything about their experience, attendees most often used words related to interacting and connecting with other people at the event. They also frequently comment on how engaged they felt during the event and how interactive it was. As the second-most common, themes for Programming and Emotion were observed at equal rates. Within Programming, feedback was evenly split between attendees describing the structure of the event and what they liked or disliked about it. As a programming tool, this highlights our survey as promising for collecting suggestions to improve future events. The third most common theme was Emotion with positive sentiment being the highest subcategory. In fact, most of the Emotion-coded themes in participant responses reflected satisfactory emotions (positive, joyful, inspiring, grateful, interesting). Only two responses were coded as negative emotions. As a note, other emotion codes were included in the initial codebook (i.e. lacking, needed) but these were not found within the collected responses, and thus were not used at a later stage. Finally, a high number of attendees indicated that they gained knowledge at the event, in agreement with quantitative results. Overall, these findings show that identity-centered programming delivered by BIN/BMA were perceived as beneficial and to be implemented effectively.

### Perceived Benefits Across Online and In-Person Events

Regardless of hybrid/online or in-person modality, on a likert scale with 5 being the highest, the average outcome ratings for belonging and community by survey respondents was 4 and qualitative feedback was overwhelmingly positive. These findings align with research on professional development programs for historically marginalized STEM graduate students, which demonstrate that combining skill-building with community activities significantly improves belonging, confidence, and professional networks (Hokanson et al., 2019; Moreira et al., 2019). Moreover, strength-based mentoring approaches that center cultural identity and community reciprocity have proven effective for Indigenous early career academics (Povey et al., 2022), suggesting parallels to the identity-centered approach implemented by BIN and BMA.

In-person formats may offer distinct benefits, consistent with research on face-to-face mentoring and immediate community engagement (Grant, 2019). It is easier for people to connect with others when in the same physical space and for the organizers to be more readily responsive to the singular event being hosted. These findings further gain meaning against broader evidence that mainstream scientific conferences remain unwelcoming for Black scientists through exclusionary practices and hostile climates (Ong et al., 2011). The ability of these Black scientist-led community-driven sessions to increase feelings of inclusivity in predominantly non-marginalized spaces is a substantial benefit to the broader community. This serves as motivation for BIN and BMA to continue hosting these events at larger in-person scientific conferences like SfN and ASV. This suggests the multi-event format’s breadth, flexibility, and sustained community building offered unique value that participants recognized and would share with colleagues.

When assessing common themes from the free-text responses, participant experiences for in-person and hybrid/online events produced similar results. Qualitative findings indicated that, regardless of conference modality, participants frequently mentioned gains in knowledge, community or identity representation, and positive sentiment when describing BlackInX events. This information is beneficial in helping event organizers know what attendees valued the most and which areas to continue to expand for future events. When asked about suggestions for improvement, respondents still indicated many positive sentiments for in-person events, even while mentioning suggestions to improve technical issues for hybrid/online events. Both event types had a similar number of responses for feedback regarding event facilitation, scheduling and timing, as well as suggestions for future events. This information is necessary for event organizers to continue optimizing events and strengthen attendee experiences.

Both online/hybrid and in-person modalities appear essential for comprehensive depth of connection, accessibility, and breadth of exposure. Research on mentoring effectiveness shows that sense of belonging and networking opportunities are key predictors of STEM persistence for historically marginalized people (Marshall et al., 2022). BlackInX events, including Black In Micro Week, Black In Neuro Week, and related community-driven sessions at larger scientific conferences simultaneously create culturally-affirming spaces for Black scientists while also providing inclusive PD opportunities for all conference attendees.

### Limitations and Future Directions

Our study examined attendee-reported belonging,community, accessibility, career value and event satisfaction across hybrid/online and in-person BlackInX events. This contributes to the growing evidence base for community-driven programming that advances equity within scientific fields. However, several limitations should be noted along with future improvements.

Response rates varied widely across events, from 4.6% for Black In Neuro Week to 66.1% for BMA at ASV (Figure 1), and the ASV event accounted for 55% of in-person responses. Non-response rates may differ systematically by event, for example if survey distribution by QR code at in-person events reached different attendees than emailed links after online events. Sensitivity analyses showed that format differences changed when the ASV event was excluded (Supplementary Table S3), indicating that cross-event and cross-format comparisons are sensitive to sample composition. Sample sizes were modest for several events and subgroups. Black In Neuro Week 2023 had 20 respondents, limiting event-specific analyses. Several race/ethnicity groups, including Black/Caribbean, East Asian, and Indigenous respondents, had fewer than 10 respondents selecting only that category and could not be included in statistical tests, and some included groups had smaller numbers on individual indicators because of missing responses (Supplementary Table S10). Larger samples across both BIN and BMA programs would allow more precise estimates and comparisons within Black diaspora groups. Moreover, the ease of access ratings for hybrid/online events represent only those who successfully registered for and accessed the programming. Individuals who experienced barriers to internet connectivity, platform navigation, or registration were not captured in our evaluation, which likely inflates accessibility ratings. Event format was confounded with programming structure and conference context. All hybrid/online events were week-long series (Black In Neuro Week and Black In Micro Week), while in-person events were single sessions held within large scientific meetings. Comparisons between formats therefore reflect this combination rather than modality alone, and future research should examine whether differences are attributable to modality, programming structure, or conference setting. Additionally, survey responses were collected post-event only, preventing measurement of change from baseline. Attendance and survey completion were also voluntary, so respondents may have been those most engaged with or enthusiastic about the programming. In addition, although respondents were informed about the intention to collect both positive and negative feedback, there remains potential for interpretative bias.

Moreover, ratings were concentrated near the scale maximum; for example, 84% of respondents gave the highest rating for likelihood to recommend (Supplementary Table S1). These ceiling effects limit the ability to detect differences between groups and events. Moreover, to meet the independence assumptions of the statistical tests, race/ethnicity was analyzed at the person level, with respondents selecting multiple categories grouped as “Multiple identities selected.” This approach does not capture differences among specific multiracial or multi-ethnic combinations, including among Black scientists with more than one diaspora identity. Future evaluations could use statistical methods that account for multiple group membership or include optional open-text identity descriptions to capture nuances that checkboxes cannot, given research showing that intersectional identities create distinct experiences in STEM (Ong et al., 2011). Repeating this work in the future with an external evaluator will strengthen understanding of our programming impact. While post-only designs capture participant perceptions and satisfaction, they cannot isolate the specific contribution of BlackInX programming from general conference experiences or pre-existing dispositions. Future evaluations could include comparison groups, such as pre- and post- event surveys or scientists attending mainstream conference sessions with and without BlackInX programming, to establish baseline belonging, accessibility and inclusion levels. Finally, future research should examine the effects of incorporating additional BlackInX events, identity-centered spaces, or community-driven programming into different STEM disciplines. The present study offers a pilot method for program evaluation of community-driven programming at hybrid/online and in-person scientific conferences, and future work may benefit from examining the replicability of these methods given changes in scientific funding, policy, and public attitudes over time.

## Acknowledgements

Thank you to Eva Davis, Elena Dominguez, I’ah Donovan-Banfield, Ariangela Kozik, Chelsey Spriggs, Kishana Taylor, and Rackeb Tesfaye for Black In Neuro and Black In Micro program implementation, and input on survey design. This research was conducted with resources provided by Odum Institute for Research in Social Science at UNC-Chapel Hill for survey programming, distribution, collection.

## Ethics Statement

This study involving human participants was reviewed by the Office of Human Research Ethics under IRB protocol (#23-1458).

## Data Availability Statement

De-identified quantitative survey data and analysis scripts are available upon request. Due to the small sample sizes in some demographic subgroups and the inclusion of open-ended responses that could compromise participant anonymity, data will be shared in aggregated form or with additional de-identification measures as appropriate. The survey instrument and codebook are available in the supplementary materials.

## References

Adams, J. D., Berry, C. A., Cohen, R., Delgado, A., Faherty, J. K., Gonzales, E., & 2030STEM Collaboration. (2022). #Change: How social media is accelerating STEM inclusion. arXiv preprint arXiv:2212.03245. https://arxiv.org/abs/2212.03245

Aktas, G., & Demirel, B. (2019). The genuine needs of conference attendees: An analysis by the modern quality function deployment. International Journal for Quality Research, 13(1), 13–32. 10.24874/ijqr13.01-02

ABRCMS. (2024). 2024 ABRCMS scientific program. https://abrcms.org/wp-content/uploads/2024/10/ABRC-2024-Program.pdf

ASM. (2023). ASM Microbe 2023 final program. https://asm.org/asm/media/events-pdfs/2023-asm-microbe-program.pdf

ASM Microbe. (2025). 2025 meeting planner. https://www.abstractsonline.com/pp8/#

Babdor, J., Fan, A. C., Wane, M., Mbiribindi, B., Mobley, A. S., Noel, J. C., & Kouame, E. (2021). Black In Immuno: Harnessing social media and digital platforms to connect the dots. Nature Reviews Immunology, 21(12), 756–757. 10.1038/s41577-021-00645-5

BBC. British Broadcasting Corporation. (2020). Charge filed against woman who called police on black birdwatcher. Retrieved from https://www.bbc.com/news/world-us-canada-53315008

Bhatnagar, R., Kim, J., & Many, J. E. (2014). Candidate surveys on program evaluation: Examining instrument reliability, validity and program effectiveness. American Journal of Educational Research, 2(8), 683–690. 10.12691/education-2-8-18

Black In Neuro. (2023). Black In Neuro annual report 2022-2023. https://blackinneuro.com/publications

Black In Neuro. (2024). Black In Neuro annual report 2023-2024. https://blackinneuro.com/publications

Black Microbiologists Association, Main website. Retrieved from https://blackinmicrobiology.org

BMA Youtube channel. Retrieved from https://www.youtube.com/c/blackinmicrobiology

Braun, V., & Clarke, V. (2019). Reflecting on reflexive thematic analysis. Qualitative Research in Sport, Exercise and Health, 11(4), 589–597. 10.1080/2159676X.2019.1628806

Caro-Diaz, E. J., Balunas, M. J., Giddings, L. A., Loesgen, S., Murphy, B. T., Naman, C. B., & Winter, J. M. (2024). Outlining the hidden curriculum: Perspectives on successfully navigating scientific conferences. Journal of Natural Products, 87(5), 1487–1492. 10.1021/acs.jnatprod.3c00867

Carroll, M. A., Boynes, S., Jerome-Majewska, L. A., & Topp, K. S. (2022). The imperative for scientific societies to change the face of academia: Recommendations for immediate action. Anatomical Record, 305(4), 1019–1031. 10.1002/ar.24735

Cordy, R. J. (2021). Centering the voices of Black parasitologists during America’s racial awakening. Trends in Parasitology, 37(5), 361–367. 10.1016/j.pt.2021.02.006

Davis, D. L. (2004, December). The National Organization for the Professional Advancement of Black Chemists and Chemical Engineers. In NASA Office of Space Science Education and Public Outreach Conference (Vol. 319, p. 270).

DNLee. (2014, November 15). You should know: Stephani Page and #BLACKandSTEM. Scientific American. https://www.scientificamerican.com/blog/urban-scientist/you-should-know-stephani-page-and-blackandstem/

Donovan-Banfield, I., Pittman, N., Kozik, A., Taylor, K., Spriggs, C., & Davis, E. (2025). Reclaiming microbiology: Scientists as community members and advocacy leaders. Microbial Genomics, 11(10), 001533. 10.1099/mgen.0.001533

Fan, W., & Yan, Z. (2010). Factors affecting response rates of the web survey: A systematic review. Computers in Human Behavior, 26(2), 132–139. 10.1016/j.chb.2009.10.015

Fletcher, T., Hooper, K., Alfonso, D. F., & Alharbi, A. (2024). Gender and STEM education: An analysis of interest and experience outcomes for Black girls within a summer engineering program. Education Sciences, 14(5), 518. 10.3390/educsci14050518

Foramitti, J., Drews, S., Klein, F., & Konc, T. (2021). The virtues of virtual conferences. Journal of Cleaner Production, 294, 126287. 10.1016/j.jclepro.2021.126287

Gewin, V. (2021). The hashtags that brought Black scientists together. Nature, 596(7872), 449–452. 10.1038/d41586-021-02223-0

Grant, C. S. (2019). Mentors, mentors everywhere: Weaving informal and formal mentoring into a robust chemical sciences mentoring quilt. In ACS Symposium Series (Vol. 1328, pp. 229–254). American Chemical Society. 10.1021/bk-2019-1328.ch015

Hauss, K. (2021). What are the social and scientific benefits of participating at academic conferences? Insights from a survey among doctoral students and postdocs in Germany. Research Evaluation, 30(1), 1–12. 10.1093/reseval/rvaa018

Hokanson, S. C., Grannan, S., Greenler, R., Gillian-Daniel, D. L., Campa, H., & Goldberg, B. B. (2019). A study of synchronous, online professional development workshops for graduate students and postdocs reveals the value of reflection and community building. Innovative Higher Education, 44, 385–398. 10.1007/s10755-019-09471-6

James, J. B., Gunn, A. L., & Akob, D. M. (2020). Binning singletons: Mentoring through networking at ASM Microbe 2019. mSphere, 5(1), e00643–19. 10.1128/mSphere.00643-19

Jimenez, M. F., Laverty, T. M., Bombaci, S. P., Wilkins, K., Bennett, D. E., & Pejchar, L. (2019). Underrepresented faculty play a disproportionate role in advancing diversity and inclusion. Nature ecology & evolution, 3(7), 1030–1033. 10.1038/s41559-019-0911-5

Johnson, M. D. L. (2020). mSphere highlights Black In Microbiology Week. mSphere, 5(5), e00966–20. 10.1128/msphere.00966-20

Maringer, K., Cunningham-Oakes, E., Lane, F., Jones, K. L., Rodrigues de Oliveira, B. F., Baba-Dikwa, A., & Khan, C. M. A. (2025). Building an inclusive culture at scientific meetings: Foundations for future progress. Microbiology, 171(2), 001527. 10.1099/mic.0.001527

Marshall, A. G., Vue, Z., Palavicino-Maggio, C. B., Neikirk, K., Beasley, H. K., Garza-Lopez, E., Murray, S. A., Martinez, D., Crabtree, A., Conley, Z. C., Vang, L., Davis, J. S., Powell-Roach, K. L., Campbell, S., Brady, L. J., Dal, A. B., Shao, B., Alexander, S., Vang, N., … Hinton, A., Jr. (2022). The role of mentoring in promoting diversity equity and inclusion in STEM education and research. Pathogens and Disease, 80(1), ftac019. 10.1093/femspd/ftac019

Moreira, R. G., Butler-Purry, K., Carter-Sowell, A., Walton, S., Juranek, I. V., Challoo, L., Lumpp, J. K., Zhao, Y., & Spaulding, A. (2019). Innovative professional development and community building activity program improves STEM URM graduate student experiences. International Journal of STEM Education, 6, Article 50.

Mostaghim, S., Moisse, K., & Silver, A. (2023). ComSciConCAN and the positive impacts on STEM graduate students’ confidence and sense of belonging. Sciential: McMaster Undergraduate Science Journal, 10, 12–19.

Murray, D. S., Richardson, L., Tesfaye, R., Nadin, D., Kelly, C., & Greenwood, P. (2021). Black in neuro, beyond one week. Journal of Neuroscience, 41(11), 2314–2317. 10.1523/JNEUROSCI.2957-20.2021

Niner, H. J., & Wassermann, S. N. (2021). Better for whom? Leveling the injustices of international conferences by moving online. Frontiers in Marine Science, 8, 638025. 10.3389/fmars.2021.638025

Norton, K. (2020, October 15). Inaugural “Black in X” weeks foster inclusivity and empowerment in STEM. PBS NOVA. https://www.pbs.org/wgbh/nova/article/inaugural-black-x-weeks-foster-inclusivity-and-empowerment-stem/

Ong, M., Wright, C., Espinosa, L. L., & Orfield, G. (2011). Inside the double bind: A synthesis of empirical research on undergraduate and graduate women of color in science, technology, engineering, and mathematics. Harvard Educational Review, 81(2), 172–209. 10.17763/haer.81.2.t022245n7x4752v2

Peeples, L. (2020). What the data say about police brutality and racial bias—and which reforms might work. Nature, 583(7814), 22–24. 10.1038/d41586-020-01846-z

Povey, R., Trudgett, M., Page, S., Locke, M. L., & Harry, M. (2022). Raising an Indigenous academic community: A strength-based approach to Indigenous early career mentoring in higher education. The Australian Educational Researcher, 49, 1009–1024. 10.1007/s13384-021-00497-4

SACNAS. (2022). 2022 SACNAS conference program. https://www.sacnas.org/hubfs/Conference/2022%20NDiSTEM%20Conference/SACNAS.2022.Pocket.Guide.v6-pre-final.pdf

Sarabipour, S., Khan, A., Seah, Y. F. S., Mwakilili, A. D., Mumoki, F. N., Sáez, P. J., Schwessinger, B., Debat, H. J., & Mestrovic, T. (2021). Changing scientific meetings for the better. Nature Human Behaviour, 5(3), 296–300. 10.1038/s41562-021-01067-y

Segarra, V. A., Blatch, S., Boyce, M., Carrero-Martinez, F., Aguilera, R. J., Leibowitz, M. J., Zavala, M. E., & Edwards, A. (2020). Scientific societies advancing STEM workforce diversity: Lessons and outcomes from the Minorities Affairs Committee of the American Society for Cell Biology. Journal of Microbiology & Biology Education, 21(1), 21.1.15. 10.1128/jmbe.v21i1.2018

Segarra, V. A., Carrero-Martínez, F., & Shugart, E. (2017). The Minorities Affairs Committee of the American Society for Cell Biology: Fostering the professional development of scientists from underrepresented minority backgrounds. CBE—Life Sciences Education, 16(2), es6. 10.1187/cbe.16-10-0288

Segarra, V. A., Primus, C., Unguez, G. A., Edwards, A., Etson, C., Flores, S. C., & Ramirez-Alvarado, M. (2020). Scientific societies fostering inclusivity through speaker diversity in annual meeting programming: A call to action. Molecular Biology of the Cell, 31(23), 2495–2501. 10.1091/mbc.E20-06-0381

SfN. (2023). Neuroscience 2023 program and exhibit guide. Society for Neuroscience. https://www.sfn.org/-/media/SfN/Documents/NEW-SfN/Meetings/Neuroscience-2023/General-Info-and-At-the-Meeting/Program-and-Exhibit-Guide-2023.pdf

SfN. (2025). Professional development workshops. Society for Neuroscience. https://www.sfn.org/meetings/neuroscience-2025/sessions-and-events/professional-development-workshops

Singleton, K. S., Tesfaye, R., Dominguez, E. N., & Dukes, A. J. (2021). An open letter to past, current and future mentors of Black neuroscientists. Nature Reviews Neuroscience, 22(2), 71–72. 10.1038/s41583-020-00421-9

Skiles, M., Yang, E., Reshef, O., Muñoz, D. R., Cintron, D., Lind, M. L., & Kumar, M. (2022). Conference demographics and footprint changed by virtual platforms. Nature Sustainability, 5(2), 149–156. 10.1038/s41893-021-00823-2

Taylor, K., Kozik, A. J., Spriggs, C., Pittman, N., & Scott, N. R. (2021). Introducing the Black Microbiologists Association. Lancet Microbe, 2(4), e131–e132. doi:10.1016/s2666-5247(21)00038-0

Wallerstein, N. B., & Duran, B. (2006). Using community-based participatory research to address health disparities. Health promotion practice, 7(3), 312–323.

Walton, C. R., Akins, C. R., Reddy, Y., & Hubbard, D. E. (2019). Design and implementation of a STEM student success program at Grambling State University. In ACS Symposium Series (Vol. 1328, pp. 103–121). American Chemical Society. 10.1021/bk-2019-1328.ch007

Wendt, J. L., Rockinson-Szapkiw, A., & Conway, A. (2019). Using technology to foster peer mentoring relationships: Development of a virtual peer mentorship model for broadening participation of underrepresented racial and ethnic minority women in STEM. In ACS Symposium Series (Vol. 1328, pp. 255–268). American Chemical Society. 10.1021/bk-2019-1328.ch016

Wenger, A. (2025). Evaluating scientific conferences: Researchers’ expectations and experiences: Results from a pre- and post-conference survey. ETH Zurich. 10.3929/ethz-b-000734283

Yancy, C. W. (2020). COVID-19 and African Americans. JAMA, 323(19), 1891–1892. doi:10.1001/jama.2020.6548

