## Supplemental File for "Community-Driven Programming to Strengthen Scientific Conference Experiences: A First Look at Black In Neuro and Black In Micro Event Outcomes"

### Supplementary Tables

#### Table S1. Distribution of single-item indicators

| Indicator | n | Mean [95% CI] | SD | Median | % 1 | % 2 | % 3 | % 4 | % 5 (ceiling) |
|---|---|---|---|---|---|---|---|---|---|
| ***Program Accessibility*** | | | | | | | | | |
| **Ease of Access** | 149 | 4.25 [4.04, 4.43] | 1.17 | 5 | 7.4 | 2 | 8.7 | 22.1 | 59.7 |
| **Event Length** | 149 | 4.21 [4.03, 4.38] | 1.06 | 4 | 6 | 0.7 | 9.4 | 34.2 | 49.7 |
| **Inclusiveness** | 149 | 4.41 [4.23, 4.57] | 1.06 | 5 | 5.4 | 2 | 5.4 | 20.8 | 66.4 |
| **Team Responsiveness** | 147 | 4.26 [4.07, 4.43] | 1.12 | 5 | 4.8 | 3.4 | 14.3 | 16.3 | 61.2 |
| ***Belonging & Community*** | | | | | | | | | |
| **Sense of Belonging** | 145 | 4.30 [4.14, 4.46] | 0.97 | 5 | 3.4 | 0.7 | 13.8 | 26.2 | 55.9 |
| **Resource Awareness** | 145 | 4.10 [3.92, 4.26] | 1.07 | 4 | 4.1 | 4.1 | 15.2 | 31 | 45.5 |
| **Community Connections** | 145 | 4.20 [4.03, 4.36] | 0.98 | 4 | 3.4 | 2.1 | 13.1 | 33.8 | 47.6 |
| **Exposure to Black Scientists** | 145 | 4.19 [4.00, 4.36] | 1.09 | 5 | 4.1 | 4.1 | 13.8 | 24.8 | 53.1 |
| ***Perceived Value*** | | | | | | | | | |
| **Career Value** | 145 | 3.87 [3.69, 4.06] | 1.14 | 4 | 4.1 | 6.9 | 26.2 | 23.4 | 39.3 |
| ***Overall Satisfaction*** | | | | | | | | | |
| **Overall Satisfaction** | 138 | 4.51 [4.37, 4.65] | 0.86 | 5 | 2.2 | 2.2 | 5.1 | 23.2 | 67.4 |
| **Would Recommend** | 160 | 4.78 [4.68, 4.86] | 0.6 | 5 | 0.6 | 1.2 | 1.9 | 12.5 | 83.8 |

***CIs are 95% percentile bootstrap intervals (2,000 resamples). Ceiling = percentage selecting the highest response (5). Percentages may not sum to 100 because of rounding.***

#### Table S2. Within-domain inter-item correlations and internal consistency (exploratory)

| Domain | Indicators | k | n (complete) | Mean inter-item r (range) | Cronbach's α [95% CI] |
|---|---|---|---|---|---|

| | | | | | |
|---|---|---|---|---|---|
| **Program Accessibility** | **Ease of Access**<br>**Event Length**<br>**Inclusiveness**<br>**Team Responsiveness** | **4** | **147** | **0.57 (0.52 to 0.65)** | **0.91 [0.88, 0.93]** |
| **Belonging & Community** | **Sense of Belonging**<br>**Resource Awareness**<br>**Community Connections**<br>**Exposure to Black Scientists** | **4** | **145** | **0.59 (0.50 to 0.64)** | **0.90 [0.87, 0.92]** |
| **Perceived Value** | **Career Value** | **1** | **145** | **single item** | **n/a** |
| **Overall Satisfaction** | **Overall Satisfaction**<br>**Would Recommend** | **2** | **138** | **0.54 (0.54 to 0.54)** | **0.49 [0.28, 0.63]** |

***Correlations are Spearman (rank-based). Brackets show 95% confidence intervals for Cronbach's α (Feldt method). Domains group related items for reporting only; each item is analysed separately and the domains are not validated scales.***

**Table S3. Sensitivity of event-format differences to sample composition**

| Indicator | Primary difference [95% CI] | Excluding BMA at ASV 2024 [95% CI] | q (FDR), excluding ASV | Event-weighted difference [95% CI] |
|---|---|---|---|---|
| ***Program Accessibility*** | | | | |
| **Ease of Access** | **-0.30 [-0.70, 0.10]** | **-0.27 [-0.86, 0.33]** | **0.515** | **-0.18 [-0.61, 0.22]** |
| **Event Length** | **-0.23 [-0.60, 0.13]** | **-0.43 [-0.86, -0.01]** | **0.107** | **-0.24 [-0.59, 0.12]** |
| **Inclusiveness** | **-0.54 [-0.90, -0.17]** | **-0.83 [-1.19, -0.47]** | **<.001** | **-0.56 [-0.92, -0.23]** |
| **Team Responsiveness** | **-0.46 [-0.85, -0.07]** | **-0.56 [-1.03, -0.08]** | **0.081** | **-0.47 [-0.89, -0.05]** |
| ***Belonging & Community*** | | | | |
| **Sense of Belonging** | **-0.24 [-0.58, 0.10]** | **-0.51 [-0.88, -0.14]** | **0.039** | **-0.22 [-0.50, 0.09]** |
| **Resource Awareness** | **-0.16 [-0.53, 0.22]** | **-0.38 [-0.80, 0.05]** | **0.152** | **-0.14 [-0.46, 0.19]** |
| **Community Connections** | **-0.07 [-0.42, 0.28]** | **-0.26 [-0.67, 0.16]** | **0.342** | **-0.01 [-0.30, 0.30]** |
| **Exposure to Black Scientists** | **0.07 [-0.31, 0.45]** | **-0.06 [-0.57, 0.44]** | **0.801** | **0.12 [-0.25, 0.49]** |
| ***Perceived Value*** | | | | |

| | | | | |
|---|---|---|---|---|
| **Career Value** | **0.10 [-0.29, 0.49]** | **0.14 [-0.40, 0.68]** | **0.670** | **0.15 [-0.25, 0.53]** |
| ***Overall Satisfaction*** | | | | |
| **Overall Satisfaction** | **-0.18 [-0.50, 0.14]** | **-0.38 [-0.75, -0.00]** | **0.107** | **-0.19 [-0.48, 0.10]** |
| **Would Recommend** | **0.20 [0.03, 0.38]** | **0.05 [-0.12, 0.22]** | **0.670** | **0.16 [0.03, 0.29]** |

***Differences are online/hybrid minus in-person. Event-weighted estimates give each event equal weight (stratified bootstrap within event). FDR: Benjamini-Hochberg across 11 indicators.***

**Table S4. Indicator ratings by Black diaspora identity (person-level)**

| Indicator | N | F (df) | $\eta^2$ [95% CI] | p (ANOVA) | q (FDR) | q (Welch, FDR) | q (Kruskal-Wallis, FDR) |
|---|---|---|---|---|---|---|---|
| ***Program Accessibility*** | | | | | | | |
| **Ease of Access** | **138** | **1.64 (3, 134)** | **0.035 [0.000, 0.099]** | **0.183** | **0.224** | **0.364** | **0.344** |
| **Event Length** | **138** | **4.68 (3, 134)** | **0.095 [0.012, 0.186]** | **0.004** | **0.042** | **0.168** | **0.066** |
| **Inclusiveness** | **138** | **2.80 (3, 134)** | **0.059 [0.000, 0.137]** | **0.043** | **0.128** | **0.342** | **0.344** |
| **Team Responsiveness** | **136** | **2.71 (3, 132)** | **0.058 [0.000, 0.136]** | **0.048** | **0.128** | **0.305** | **0.344** |
| ***Belonging & Community*** | | | | | | | |
| **Sense of Belonging** | **134** | **2.55 (3, 130)** | **0.056 [0.000, 0.133]** | **0.058** | **0.128** | **0.217** | **0.329** |
| **Resource Awareness** | **134** | **1.66 (3, 130)** | **0.037 [0.000, 0.103]** | **0.180** | **0.224** | **0.343** | **0.344** |
| **Community Connections** | **134** | **2.34 (3, 130)** | **0.051 [0.000, 0.126]** | **0.077** | **0.140** | **0.217** | **0.344** |
| **Exposure to Black Scientists** | **134** | **3.49 (3, 130)** | **0.075 [0.002, 0.160]** | **0.018** | **0.097** | **0.168** | **0.264** |
| ***Perceived Value*** | | | | | | | |
| **Career Value** | **134** | **1.65 (3, 130)** | **0.037 [0.000, 0.103]** | **0.181** | **0.224** | **0.343** | **0.344** |

| | | | | | | | |
|---|---|---|---|---|---|---|---|
| ***Overall Satisfaction*** | | | | | | | |
| **Overall Satisfaction** | **128** | **0.82 (3, 124)** | **0.019 [0.000, 0.070]** | **0.487** | **0.487** | **0.425** | **0.344** |
| **Would Recommend** | **148** | **1.18 (3, 144)** | **0.024 [0.000, 0.077]** | **0.319** | **0.351** | **0.343** | **0.329** |

***Each respondent counted once; see Methods for category definitions. Groups tested: Black/African, Black/African American, Black and another identity, and does not identify as Black (groups with at least 10 respondents). FDR: Benjamini-Hochberg across 11 indicators.***

**Table S5. Pairwise comparisons between race/ethnicity groups for event length (person-level)**

| Comparison | Difference [95% CI] | p (Tukey) |
|---|---|---|
| ***Event Length*** | | |
| **Black/African American vs. Black/African** | **0.91 [0.14, 1.67]** | **0.011** |
| **Hispanic or Latinx vs. Black/African** | **0.94 [-0.31, 2.20]** | **0.255** |
| **Multiple identities selected vs. Black/African** | **0.80 [-0.03, 1.63]** | **0.069** |
| **South Asian vs. Black/African** | **0.12 [-0.89, 1.13]** | **0.999** |
| **White vs. Black/African** | **0.77 [0.03, 1.50]** | **0.036** |
| **Hispanic or Latinx vs. Black/African American** | **0.04 [-1.24, 1.31]** | **1.000** |
| **Multiple identities selected vs. Black/African American** | **-0.11 [-0.98, 0.77]** | **0.999** |
| **South Asian vs. Black/African American** | **-0.79 [-1.83, 0.26]** | **0.255** |
| **White vs. Black/African American** | **-0.14 [-0.92, 0.64]** | **0.995** |
| **Multiple identities selected vs. Hispanic or Latinx** | **-0.14 [-1.46, 1.18]** | **1.000** |
| **South Asian vs. Hispanic or Latinx** | **-0.82 [-2.26, 0.62]** | **0.566** |
| **White vs. Hispanic or Latinx** | **-0.18 [-1.44, 1.08]** | **0.999** |
| **South Asian vs. Multiple identities selected** | **-0.68 [-1.77, 0.42]** | **0.474** |
| **White vs. Multiple identities selected** | **-0.03 [-0.88, 0.81]** | **1.000** |
| **White vs. South Asian** | **0.64 [-0.38, 1.66]** | **0.452** |

***Shown for event length, the only indicator that differed across groups after FDR correction (Supplementary Table S9). Difference = first group minus second group. Tukey-adjusted 95% CIs and p values; all 15 comparisons are shown, not only those with small p values. Comparisons for the other indicators are available from the authors.***

**Table S6. Race/ethnicity differences before and after adjusting for event**

| Indicator | N | F (df), adjusted | Partial $\eta^2$ | q (FDR), unadjusted | q (FDR), adjusted for event |
| --- | --- | --- | --- | --- | --- |
| *Program Accessibility* | | | | | |
| Ease of Access | 136 | 1.39 (5, 127) | 0.052 | 0.210 | 0.431 |
| Event Length | 136 | 3.00 (5, 127) | 0.106 | 0.039 | 0.150 |
| Inclusiveness | 136 | 1.17 (5, 127) | 0.044 | 0.143 | 0.512 |
| Team Responsiveness | 134 | 1.38 (5, 125) | 0.052 | 0.143 | 0.431 |
| *Belonging & Community* | | | | | |
| Sense of Belonging | 132 | 2.28 (5, 123) | 0.085 | 0.088 | 0.281 |
| Resource Awareness | 132 | 0.90 (5, 123) | 0.035 | 0.318 | 0.562 |
| Community Connections | 132 | 0.92 (5, 123) | 0.036 | 0.318 | 0.562 |
| Exposure to Black Scientists | 132 | 2.02 (5, 123) | 0.076 | 0.143 | 0.297 |
| *Perceived Value* | | | | | |
| Career Value | 132 | 1.43 (5, 123) | 0.055 | 0.383 | 0.431 |
| *Overall Satisfaction* | | | | | |
| Overall Satisfaction | 125 | 0.41 (5, 116) | 0.017 | 0.826 | 0.841 |
| Would Recommend | 145 | 0.86 (5, 135) | 0.031 | 0.318 | 0.562 |

***Adjusted test compares y ~ event with y ~ event + race/ethnicity (person-level groups with $n \geq 10$). FDR: Benjamini-Hochberg across 11 indicators. Figure 2 shows which events each group's respondents attended.***

#### Table S7. List of questions included in post-survey across all events. Likert scale questions utilized a 5-point scale, where *5=strongly agree, extremely satisfied or extremely likely. Multiple answer choices for remaining questions included **=you

**may choose more than one; †=yes, no, maybe, does not apply; or alternatively ‡=free-text response.**

| *Measurement* | *Survey Item* | *Query* |
| --- | --- | --- |
| **Change in knowledge** | | **[BlackInX] is helping me learn how to…*** |
| | **Equity & Inclusion** | **Identify gaps in the field surrounding visibility of Black scientists** |
| | **Equity & Inclusion** | **Understand the challenges faced by Black scientists** |
| | **Equity & Inclusion** | **Decide on steps I can take to strengthen my mentoring** |
| | **Equity & Inclusion** | **Find ways to increase belonging for all scientists within spaces that I work/learn** |
| **Pursue an opportunity** | | **Through my interactions with [BlackInX] presenters, community members, and/or event attendees, *I am empowered to…*** |
| | **Training** | **Apply for an academic program (i.e graduate program, postbacc)** |
| | **Funding** | **Apply for a fellowship or grant** |
| | **Employment** | **Apply for a position of employment** |
| | **Exploration** | **Learn more about a specific program, position, or grant** |
| | **Not listed** | **Find a different opportunity not listed above** |
| **Program accessibility** | | **Through my interactions with [BlackInX] during [conference], *I was satisfied with…*** |
| | **Access** | **Ease of access to [BlackInX] events** |
| | **Event length** | **Length of events** |
| | **Inclusion** | **Inclusiveness of events** |
| | **Team response** | **Responsiveness of the [BlackInX] team** |
| **Belonging and Community** | | **Through my interactions with [BlackInX] presenters, community members, and/or event attendees, *I have gained…*** |
| | **Sense of belonging** | **A greater sense of belonging and community in [neuroscience or microbiology] fields** |
| | **Knowledge of resources** | **An increased awareness of resources available to me** |
| | **Connected to community** | **Increased connections to [BlackInX] community members** |
| | **Exposure to Black scientists** | **Exposure to a breadth of work from Black [neuroscientists or microbiologists]** |

| | | |
| --- | --- | --- |
| | **Knowledge in my field** | **New knowledge relevant to my field or interests** |
| **Impact on networking** | | **Describe how [BlackInX] impacted your networking during [conference]. Through my interactions with BMA presenters, community members, and/or event attendees, *I met someone that I would like to…**** |
| | **STEM network** | **Collaborate with** |
| | **STEM network** | **Invite to speak at an event** |
| | **STEM network** | **Keep in touch with** |
| | **STEM network** | **Learn more about their work, research, or product** |
| | **STEM network** | **Talk with about my work, research, or product** |
| | **STEM network** | **Does not apply** |
| **Perceived value** | **Value** | **[BlackInX] enriched my conference experience during [conference name]** |
| | **Innovation** | **During [conference], I feel that [BlackInX] introduced me to something that I consider innovative or insightful** |
| **Program satisfaction** | **Satisfied** | **Overall, how satisfied are you interacting with [BlackInX] during [conference]?** |
| | **Would recommend** | **How likely are you to recommend attending a [BlackInX] event to others?** |
| | **Personal experience** | **How would you describe your experience interacting with [BlackInX] during [conference]?**** |
| | **Suggestion** | **Is there anything we could improve?**** |

**Table S8. Attendee-reported outcomes by event format**

| Indicator | Online/hybrid<br>Mean [95% CI] | In-person<br>Mean [95% CI] | Mean difference<br>[95% CI] | t (df) | d [95% CI] | % rating 5:<br>difference [95% CI] | p<br>(Welch) | q<br>(FDR) | q (Mann-Whitney, FDR) |
| --- | --- | --- | --- | --- | --- | --- | --- | --- | --- |
| ***Program Accessibility*** | | | | | | | | | |
| **Ease of Access** | **4.07 [3.75, 4.37]<br>n = 59** | **4.37 [4.13, 4.58]<br>n = 90** | **-0.30<br>[-0.70, 0.10]** | **-1.48<br>(111.1)** | **-0.26<br>[-0.59, 0.07]** | **-14.7<br>[-32.2, 2.8]** | **0.141** | **0.365** | **0.223** |

| | | | | | | | | | |
|---|---|---|---|---|---|---|---|---|---|
| **Event Length** | **4.07 [3.76, 4.36]<br>n = 59** | **4.30 [4.08, 4.50]<br>n = 90** | **-0.23<br>[-0.60, 0.13]** | **-1.26<br>(108.2)** | **-0.22<br>[-0.55, 0.11]** | **-6.5<br>[-24.2, 11.3]** | **0.210** | **0.385** | **0.455** |
| **Inclusiveness** | **4.08 [3.78, 4.37]<br>n = 59** | **4.62 [4.44, 4.79]<br>n = 90** | **-0.54<br>[-0.90, -0.17]** | **-2.92<br>(97)** | **-0.52<br>[-0.86, -0.19]** | **-28.6<br>[-45.4, -11.8]** | **0.004** | **0.048** | **0.004** |
| **Team Responsiveness** | **3.98 [3.64, 4.29]<br>n = 59** | **4.44 [4.24, 4.64]<br>n = 88** | **-0.46<br>[-0.85, -0.07]** | **-2.35<br>(101.2)** | **-0.42<br>[-0.75, -0.08]** | **-20.2<br>[-37.6, -2.8]** | **0.021** | **0.079** | **0.050** |
| ***Belonging & Community*** | | | | | | | | | |
| **Sense of Belonging** | **4.16 [3.86, 4.42]<br>n = 57** | **4.40 [4.20, 4.57]<br>n = 88** | **-0.24<br>[-0.58, 0.10]** | **-1.39<br>(103.2)** | **-0.25<br>[-0.58, 0.09]** | **-11.1<br>[-29.1, 6.9]** | **0.166** | **0.365** | **0.387** |
| **Resource Awareness** | **4.00 [3.70, 4.28]<br>n = 57** | **4.16 [3.93, 4.35]<br>n = 88** | **-0.16<br>[-0.53, 0.22]** | **-0.84<br>(104.9)** | **-0.15<br>[-0.48, 0.19]** | **-2.7<br>[-20.7, 15.3]** | **0.401** | **0.552** | **0.616** |
| **Community Connections** | **4.16 [3.86, 4.42]<br>n = 57** | **4.23 [4.03, 4.42]<br>n = 88** | **-0.07<br>[-0.42, 0.28]** | **-0.39<br>(101)** | **-0.07<br>[-0.40, 0.26]** | **5.4<br>[-12.7, 23.5]** | **0.694** | **0.720** | **0.866** |
| **Exposure to Black Scientists** | **4.23 [3.91, 4.51]<br>n = 57** | **4.16 [3.95, 4.35]<br>n = 88** | **0.07<br>[-0.31, 0.45]** | **0.36<br>(105.7)** | **0.06<br>[-0.27, 0.40]** | **10.8<br>[-7.1, 28.7]** | **0.720** | **0.720** | **0.490** |
| ***Perceived Value*** | | | | | | | | | |
| **Career Value** | **3.93 [3.63, 4.23]<br>n = 57** | **3.83 [3.60, 4.05]<br>n = 88** | **0.10<br>[-0.29, 0.49]** | **0.51<br>(113.1)** | **0.09<br>[-0.25, 0.42]** | **7.5<br>[-10.3, 25.3]** | **0.612** | **0.720** | **0.557** |
| ***Overall Satisfaction*** | | | | | | | | | |
| **Overall Satisfaction** | **4.41 [4.13, 4.65]<br>n = 54** | **4.58 [4.42, 4.74]<br>n = 84** | **-0.18<br>[-0.50, 0.14]** | **-1.09<br>(89.2)** | **-0.20<br>[-0.55, 0.14]** | **-7.3<br>[-25.0, 10.4]** | **0.277** | **0.436** | **0.535** |

| | | | | | | | | | |
|---|---|---|---|---|---|---|---|---|---|
| **Would Recommend** | **4.91 [4.78, 5.00]<br>n = 55** | **4.70 [4.56, 4.82]<br>n = 105** | **0.20<br>[0.03, 0.38]** | **2.32<br>(149)** | **0.34<br>[0.01, 0.67]** | **16.5<br>[5.1, 27.8]** | **0.022** | **0.079** | **0.047** |

***Online/hybrid: week-long series (BIM Week 2023, BIN Week 2023). In-person: single sessions at host conferences (BIN at SfN 2023, BMA at ASM 2023, BMA at ASV 2024). Formats differ in modality, duration/programming structure, and conference context, so differences cannot be attributed to modality alone. Differences are online/hybrid minus in-person. Group CIs: percentile bootstrap (2,000 resamples). Difference CIs and t: Welch t-test. d: Cohen's d. q (FDR): Benjamini-Hochberg across 11 indicators. % rating 5 = share choosing the top response, reported to aid interpretation given ceiling effects.***

**Table S9. Indicator ratings by self-identified race/ethnicity (person-level)**

| Indicator | N | F (df) | $\eta^2$ [95% CI] | p (ANOVA) | q (FDR) | q (Welch, FDR) | q (Kruskal-Wallis, FDR) |
|---|---|---|---|---|---|---|---|
| ***Program Accessibility*** | | | | | | | |
| **Ease of Access** | **136** | **1.81 (5, 130)** | **0.065 [0.000, 0.132]** | **0.115** | **0.210** | **0.086** | **0.210** |
| **Event Length** | **136** | **3.71 (5, 130)** | **0.125 [0.017, 0.213]** | **0.004** | **0.039** | **0.086** | **0.036** |
| **Inclusiveness** | **136** | **2.14 (5, 130)** | **0.076 [0.000, 0.149]** | **0.064** | **0.143** | **0.231** | **0.392** |
| **Team Responsiveness** | **134** | **2.22 (5, 128)** | **0.080 [0.000, 0.154]** | **0.056** | **0.143** | | **0.210** |
| ***Belonging & Community*** | | | | | | | |
| **Sense of Belonging** | **132** | **2.91 (5, 126)** | **0.104 [0.004, 0.187]** | **0.016** | **0.088** | | **0.066** |
| **Resource Awareness** | **132** | **1.37 (5, 126)** | **0.052 [0.000, 0.112]** | **0.239** | **0.318** | **0.417** | **0.409** |
| **Community Connections** | **132** | **1.32 (5, 126)** | **0.050 [0.000, 0.108]** | **0.260** | **0.318** | **0.417** | **0.473** |
| **Exposure to Black Scientists** | **132** | **2.14 (5, 126)** | **0.078 [0.000, 0.152]** | **0.065** | **0.143** | **0.231** | **0.376** |
| ***Perceived Value*** | | | | | | | |
| **Career Value** | **132** | **1.13 (5, 126)** | **0.043 [0.000, 0.097]** | **0.348** | **0.383** | **0.538** | **0.541** |

| | | | | | | | |
| --- | --- | --- | --- | --- | --- | --- | --- |
| ***Overall Satisfaction*** | | | | | | | |
| **Overall Satisfaction** | **125** | **0.43 (5, 119)** | **0.018 [0.000, 0.043]** | **0.826** | **0.826** | **0.823** | **0.658** |
| **Would Recommend** | **145** | **1.45 (5, 139)** | **0.050 [0.000, 0.107]** | **0.209** | **0.318** | | **0.221** |

***Each respondent counted once. Respondents selecting 2+ categories grouped as 'Multiple identities selected'. Groups with fewer than 10 respondents reported descriptively only. Groups tested: Black/African, Black/African American, Hispanic or Latinx, South Asian, White, Multiple identities selected. FDR: Benjamini-Hochberg across 11 indicators. Welch and Kruskal-Wallis tests shown as robustness checks given skew and unequal variances. Blank Welch cells (Team Responsiveness, Sense of Belonging, Would Recommend): Welch's ANOVA cannot be computed when every respondent in one group gave the same rating; Welch q values adjust across the indicators with a value.***

**Table S10. Mean ratings [95% CI] by self-identified race/ethnicity (person-level)**

| Indicator | Black/African | Black/African American | Hispanic or Latinx | South Asian | White | Multiple identities selected |
| --- | --- | --- | --- | --- | --- | --- |
| ***Program Accessibility*** | | | | | | |
| **Ease of Access** | **3.86 [3.37, 4.34]**<br>**n = 35** | **4.43 [3.96, 4.79]**<br>**n = 28** | **4.86 [4.57, 5.00]**<br>**n = 7** | **3.75 [3.08, 4.34]**<br>**n = 12** | **4.36 [3.97, 4.73]**<br>**n = 33** | **4.43 [3.95, 4.81]**<br>**n = 21** |
| **Event Length** | **3.63 [3.14, 4.09]**<br>**n = 35** | **4.54 [4.18, 4.82]**<br>**n = 28** | **4.57 [4.29, 4.86]**<br>**n = 7** | **3.75 [3.17, 4.33]**<br>**n = 12** | **4.39 [4.00, 4.70]**<br>**n = 33** | **4.43 [4.14, 4.67]**<br>**n = 21** |
| **Inclusiveness** | **3.94 [3.43, 4.43]**<br>**n = 35** | **4.61 [4.25, 4.86]**<br>**n = 28** | **4.86 [4.57, 5.00]**<br>**n = 7** | **4.25 [3.58, 4.75]**<br>**n = 12** | **4.58 [4.21, 4.85]**<br>**n = 33** | **4.62 [4.33, 4.86]**<br>**n = 21** |
| **Team Responsiveness** | **3.80 [3.31, 4.23]**<br>**n = 35** | **4.32 [3.93, 4.68]**<br>**n = 28** | **5.00 [5.00, 5.00]**<br>**n = 5** | **4.17 [3.58, 4.58]**<br>**n = 12** | **4.52 [4.18, 4.79]**<br>**n = 33** | **4.52 [4.14, 4.86]**<br>**n = 21** |
| ***Belonging & Community*** | | | | | | |
| **Sense of Belonging** | **3.94 [3.47, 4.35]**<br>**n = 34** | **4.56 [4.30, 4.81]**<br>**n = 27** | **5.00 [5.00, 5.00]**<br>**n = 6** | **4.36 [3.91, 4.82]**<br>**n = 11** | **4.06 [3.73, 4.36]**<br>**n = 33** | **4.67 [4.38, 4.90]**<br>**n = 21** |
| **Resource Awareness** | **3.74 [3.29, 4.15]**<br>**n = 34** | **4.33 [3.96, 4.67]**<br>**n = 27** | **4.67 [4.00, 5.00]**<br>**n = 6** | **4.00 [3.27, 4.64]**<br>**n = 11** | **4.09 [3.70, 4.42]**<br>**n = 33** | **4.19 [3.86, 4.52]**<br>**n = 21** |

| | | | | | | |
|---|---|---|---|---|---|---|
| **Community Connections** | **3.88 [3.44, 4.26]<br>n = 34** | **4.48 [4.19, 4.74]<br>n = 27** | **4.50 [3.83, 5.00]<br>n = 6** | **4.18 [3.45, 4.82]<br>n = 11** | **4.12 [3.82, 4.39]<br>n = 33** | **4.33 [4.00, 4.62]<br>n = 21** |
| **Exposure to Black Scientists** | **3.68 [3.18, 4.12]<br>n = 34** | **4.41 [4.00, 4.74]<br>n = 27** | **4.17 [3.50, 4.83]<br>n = 6** | **4.09 [3.27, 4.73]<br>n = 11** | **4.27 [3.94, 4.58]<br>n = 33** | **4.52 [4.29, 4.76]<br>n = 21** |
| ***Perceived Value*** | | | | | | |
| **Career Value** | **3.50 [3.06, 3.94]<br>n = 34** | **3.93 [3.44, 4.37]<br>n = 27** | **4.33 [3.67, 5.00]<br>n = 6** | **4.00 [3.27, 4.64]<br>n = 11** | **4.03 [3.67, 4.36]<br>n = 33** | **4.05 [3.67, 4.43]<br>n = 21** |
| ***Overall Satisfaction*** | | | | | | |
| **Overall Satisfaction** | **4.41 [4.03, 4.72]<br>n = 29** | **4.71 [4.43, 4.93]<br>n = 28** | **4.33 [3.00, 5.00]<br>n = 6** | **4.45 [3.73, 5.00]<br>n = 11** | **4.56 [4.31, 4.78]<br>n = 32** | **4.47 [4.11, 4.79]<br>n = 19** |
| **Would Recommend** | **4.76 [4.59, 4.91]<br>n = 34** | **4.91 [4.73, 5.00]<br>n = 33** | **5.00 [5.00, 5.00]<br>n = 6** | **4.92 [4.75, 5.00]<br>n = 12** | **4.59 [4.28, 4.82]<br>n = 39** | **4.86 [4.71, 5.00]<br>n = 21** |

***Groups listed alphabetically, with multiple identities last; ordering does not imply ranking. Percentile bootstrap CIs (2,000 resamples). Overlapping intervals and unequal group sizes warrant cautious interpretation. Intervals of zero width indicate all respondents in that group gave the same rating (Hispanic or Latinx, Sense of Belonging: n=6; Hispanic or Latinx, Would Recommend: n=6; Hispanic or Latinx, Team Responsiveness: n=5).***
